# Sub-Ångström Global and Partial Cryo-EM Fitting and Proteome-Scale Search via FlashVESPER

**DOI:** 10.64898/2026.12.12.773568

**Authors:** Shu Li, Han Zhu, Genki Terashi, Daisuke Kihara

**Affiliations:** Department of Computer Science, Purdue University, West Lafayette, Indiana, 47907, USA; Department of Biological Sciences, Purdue University, West Lafayette, Indiana, 47907, USA

**Keywords:** Cryo-electron microscopy, Cryo-electron tomography, Rigid-body fitting, Electron-density map alignment, Proteome screening, Computational structural biology

## Abstract

At 8–20 Å resolution, *de novo* modeling from cryo-electron microscopy (cryo-EM) and in situ cryo-electron tomography (cryo-ET) maps breaks down. Structural interpretation instead relies on rigid-body fitting of domains, atomic models, or subcomplex maps into larger densities. Existing exhaustive fitting methods remain computationally expensive for large-scale screening and lose accuracy in crowded multi-subunit maps. Here we introduce FlashVESPER, a cross-platform three-stage continuous fitting and proteome-screening engine. FlashVESPER combines grid-adaptive Difference-of-Gaussians band-pass gradient vectors, a sharp 2.5 Å atomic probe, and continuous off-grid refinement ending directly on the deposited map. Across a 57-chain benchmark, FlashVESPER recovers 96–98% of map-to-map partial fits at 0.22–0.23 Å median RMSD and 71% of structure-to-map fits at 0.56 Å median RMSD. Fits finish in under a second, running more than 100-fold faster than existing methods on both GPUs and multi-core CPUs. FlashVESPER also screens all 21,615 AlphaFold mouse proteins against in situ cryo-ET densities in 11.6 min to identify target subunits at rank 1, and integrates into UCSF ChimeraX.

## Introduction

At near-atomic resolution below ∼3–3.5 Å, clearly resolved amino-acid side chains allow automated *de novo* methods to trace polypeptide backbones and assign sequences directly from cryo-electron microscopy (cryo-EM) density^1–3^. Across flexible peripheral subunits, conformational intermediates, single-particle reconstructions spanning 4–20 Å, and in situ cryo-electron tomography (cryo-ET) subtomogram averages spanning 5–30 Å^4–7^, however, side-chain densities become indistinct and target subvolumes are surrounded by adjacent subunits. Deep-learning methods have extended feature detection and sequence-guided *de novo* modeling into intermediate 4– 8 Å maps when target sequences are known^8–11^. Beyond ∼8 Å, however, *de novo* modeling breaks down. Even at 4–8 Å, structural interpretation relies on rigid-body fitting to assemble subcomplex maps or predicted atomic models^12,13^ into larger multi-chain complexes^14,15^ and to compare conformational states. When the molecular identity of a density region is unknown, modeling further requires large-scale rigid-body screening across hundreds of candidate domains or entire proteomes^16–20^.

Existing fitting approaches remain computationally demanding for interactive or proteome-scale workloads and lose placement accuracy in unsegmented multi-subunit maps. Global shape-descriptor search engines such as EM-SURFER^21^ and Omokage Search^22^ rapidly filter whole-map archives but cannot perform localized partial matching or return rigid-body poses. Local real-space optimizers such as UCSF ChimeraX fitmap^23,24^ converge reliably only near the true basin, forcing domain- and proteome-screening pipelines^17,18,20^ to run hundreds of random restarts per candidate. Multi-stage protocols such as DEMO-EMfit^25^ instead combine global pose search with costly evolutionary and real-space refinement. Descriptor-based methods such as CryoAlign^26^, CryoAlign2^27^, and gmfit^28,29^ compress maps into keypoint clouds or Gaussian mixtures, which accelerates whole-map alignment but loses accuracy during partial fitting into crowded multi-chain complexes. Exhaustive fast Fourier transform (FFT) fitting methods such as Situs COLORES^30,31^, PowerFit^32^, and our VESPER algorithm^33^ guarantee global orientation and translation coverage without starting guesses. In particular, VESPER showed on map-to-map alignment that matching local density gradient vectors outperforms scalar cross-correlation, and VESPER_CUDA^14,34^ extended this search to GPU FFTs in PyTorch. Yet FFT accelerates only translational correlation at a fixed orientation, so finer rotational angle spacing expands the number of 3D transforms cubically while finer grid voxel spacing cubically increases 3D grid volume and memory traffic. Legacy CPU loops and general deep-learning framework dispatch overhead therefore restrict existing FFT-based fitting methods to coarse angular and grid spacings. Stopping on discrete grid vertices then leaves a 1.5–4 Å accuracy floor without continuous off-grid refinement on the original deposited map. Across paradigms, broad density smoothing bleeds across subunit interfaces, and blurring atomic models down to the map’s reported resolution erases fine secondary-structure ridges needed for accurate orientation alignment.

Here we present FlashVESPER, a cross-platform GPU- and CPU-accelerated continuous fitting and proteome-screening engine that addresses these accuracy and throughput barriers. FlashVESPER pairs uniform orientation sampling^35^ with grid-adaptive Difference-of-Gaussians band-pass gradient vectors^36^, a sharp 2.5 Å atomic probe, and two continuous off-grid refinement stages ending directly on the deposited density map^37^. It also eliminates redundant GPU memory transfers across CUDA^38^, Apple Metal, Vulkan, multithreaded CPUs, and UCSF ChimeraX^24^. Together, these advances deliver sub-Ångström partial and whole-map fitting in under a second on GPUs and within 1–2 s on multi-core CPUs, and enable proteome-wide cryo-ET screening in minutes.

## Results

### Overview of the FlashVESPER three-stage pipeline

Given a reference cryo-EM map and either a query map or an atomic structure converted into a simulated probe density, FlashVESPER determines global rigid-body placement without manual initialization through a three-stage pipeline (Fig. 1a). Both volumes are first resampled onto a uniform cubic search grid and converted into fields of local unit density-gradient vectors above contour threshold. In Stage 1, FlashVESPER exhaustively searches uniformly sampled three-dimensional rotations on its accelerated 3D FFT engine. At each rotation, 3D FFT correlation computes the sum of voxel-wise dot products between rotated query vectors and reference vectors across all discrete grid translations. Peak placements are deduplicated across orientations to retain a non-redundant pool of top candidate poses alongside orientation-calibrated Z-scores for database ranking. In Stage 2, these top candidates enter continuous six-degree-of-freedom rigid-body space for off-grid vector gradient ascent on the reference vector grid, breaking the half-voxel accuracy floor of discrete search. In Stage 3, distinct converged poses undergo continuous gradient-based refinement^37^ directly against the original deposited density map at its original voxel spacing to recover fine structural contours lost during search-grid resampling. Alongside its default exhaustive search, FlashVESPER provides an optional fast mode that accelerates fine-angle fitting and large-scale screening through coarse-to-fine orientation pruning, half-precision spectral correlation, and bounded refinement.

**Fig. 1.**
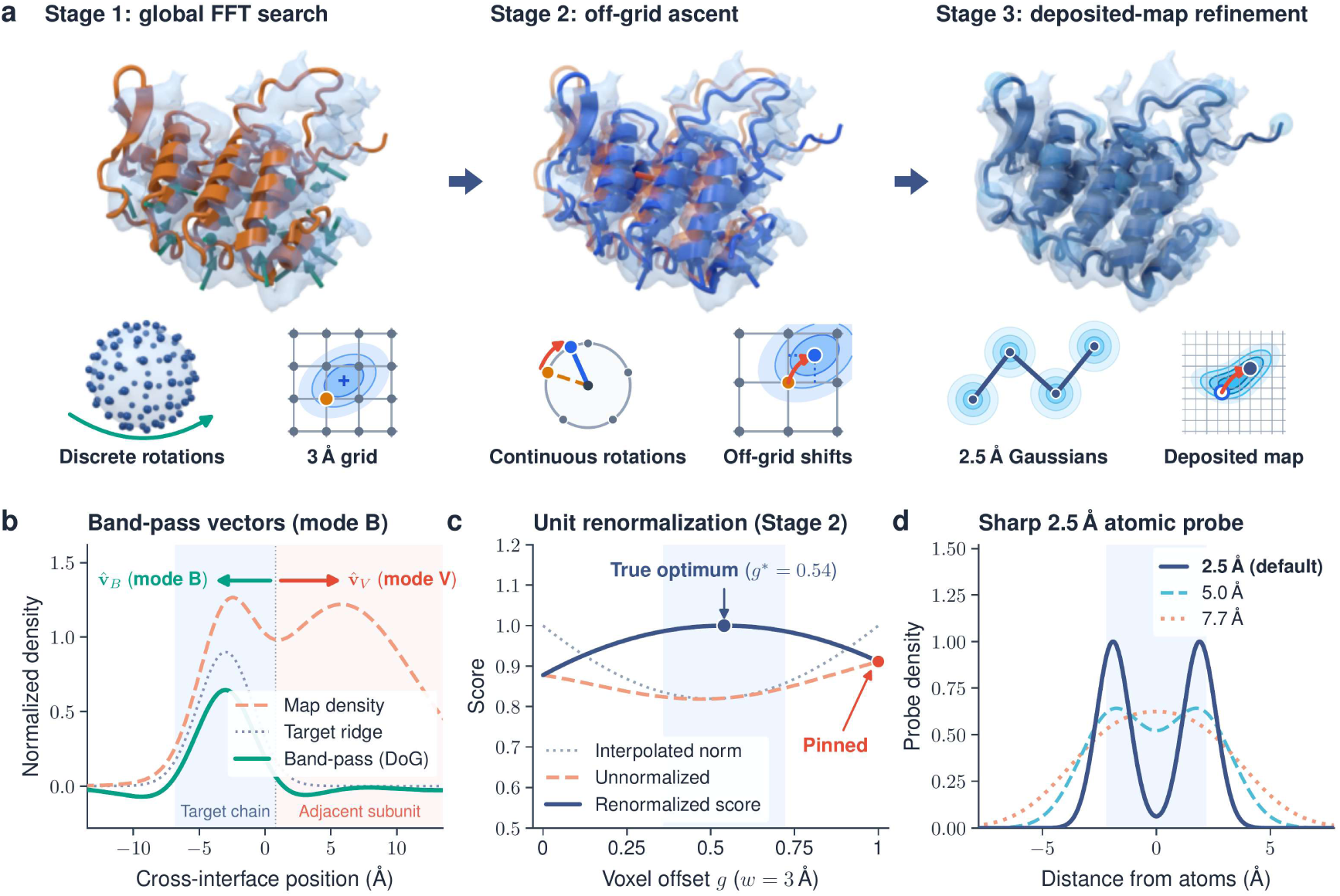
The FlashVESPER three-stage continuous fitting pipeline and its design principles. **a**, Three-stage optimization illustrated by fitting predicted domain I7M317_D1 into segmented cryo-EM map density2 (EMD-29685) from the DomainFit benchmark dataset: global Difference-of-Gaussians (DoG) band-pass FFT search over a super-Fibonacci SO(3) spiral on a 3 Å cubic grid (Stage 1), unit-renormalized off-grid vector ascent in continuous SE(3) (S_asc_; Stage 2), and continuous gradient-based refinement with a 2.5 Å Gaussian atomic probe directly against the original deposited map (S_ref_; Stage 3). Bottom schematics illustrate discrete versus continuous orientation sampling and the 2.5 Å Gaussian atomic probe (left) alongside pose progression from the 3 Å search grid to off-grid cell interiors and the fine deposited-map grid (right). **b**, Overcoming neighboring-density interference in medium-to-low-resolution maps: conventional mean-shift smoothing (mode V, ***v̂***_*V*_) bleeds across subunit interfaces and is deflected toward the adjacent subunit (red arrow), whereas 3–8 Å DoG band-pass filtering (mode B, ***v̂***_*B*_) suppresses >8 Å background envelopes to lock onto the target-chain ridge (teal arrow). **c**, Eliminating grid-pinning bias in Stage 2: naive trilinear interpolation **f**(**g**) shrinks vector norms inside voxel interiors (ǁ **f** ǁ_2_< 1), so the unnormalized score is pinned to a grid vertex (g = 1); unit renormalization **n**(**g**) = **f**(**g**)/ǁ **f**(**g**) ǁ_2_ weighted by active support ℎ(**g**) restores a smooth off-grid objective with its optimum inside the cell (g^∗^ = 0.54, blue shading). **d**, Sharp 2.5 Å atomic probe (σ_sim_ = 0.72 Å, 3σ_sim_ = 2.16 Å, blue shading) versus blurring to a map’s reported resolution (R_sim_ = 5.0 and 7.7 Å), preserving high-contrast secondary-structure ridges for Stage 1 orientation alignment (71% versus 58% structure-to-map recovery at EMDB-reported resolutions; Fig. 3b) while keeping the Stage 3 3σ_sim_ deposited-map refinement neighborhood compact.

Across these three stages, four methodological designs overcome the accuracy limits of conventional discrete alignment (Fig. 1a–d). First, Stage 1 samples orientations via a super-Fibonacci spiral^35^, eliminating the polar clustering and symmetry redundancies of Euler grids. Second, rather than unfiltered mean-shift density vectors, denoted mode V, FlashVESPER extracts unit gradient vectors from a grid-adaptive Difference-of-Gaussians (DoG) band-pass filter, denoted mode B^36^ (Fig. 1b). On standard grids with spacing up to 4 Å, the 3–8 Å passband suppresses broad background envelopes coarser than 8 Å to isolate secondary-structure ridges such as α-helices and *β*-sheets, preventing dense adjacent subunits from deflecting gradients across chain boundaries. On coarser grids above 4 Å, such as 7 Å archive retrieval, scaling the filter widths proportionally to grid spacing prevents sampling artifacts while preserving domain-scale contrast. Third, in Stage 2, naive trilinear interpolation of a unit-vector grid shrinks vector magnitudes inside voxel interiors and artificially pins optima to grid vertices. FlashVESPER eliminates this grid-pinning bias by maximizing a unit-renormalized trilinear objective weighted by active voxel support using exact analytical gradients (Fig. 1c). Fourth, for atomic structure queries without a user-specified probe resolution, FlashVESPER synthesizes a sharp 2.5 Å Gaussian probe rather than blurring the model to the map’s reported resolution. This sharp probe preserves high-contrast secondary-structure gradients for Stage 1 orientation alignment while keeping the Stage 3 local atomic neighborhood compact (Fig. 1d).

### Accuracy and speed on the 57-chain VESPER benchmark

We evaluated FlashVESPER alongside 10 published fitting and map-alignment baselines on the 57-chain VESPER benchmark^33^ (Fig. 2, Extended Data Table 1). The benchmark comprises 57 protein and nucleic-acid chains across 9 cryo-EM maps spanning 3.9–18.0 Å EMDB-reported resolution, each tested from three randomized starting frames (*n* = 171 cases per task). Top-1 poses were scored without post-fit superposition against the deposited chain or any identical symmetric copy in homo-oligomeric complexes, counting hits within 6 Å RMSD as *found* and within 2 Å as *precise*.

**Fig. 2.**
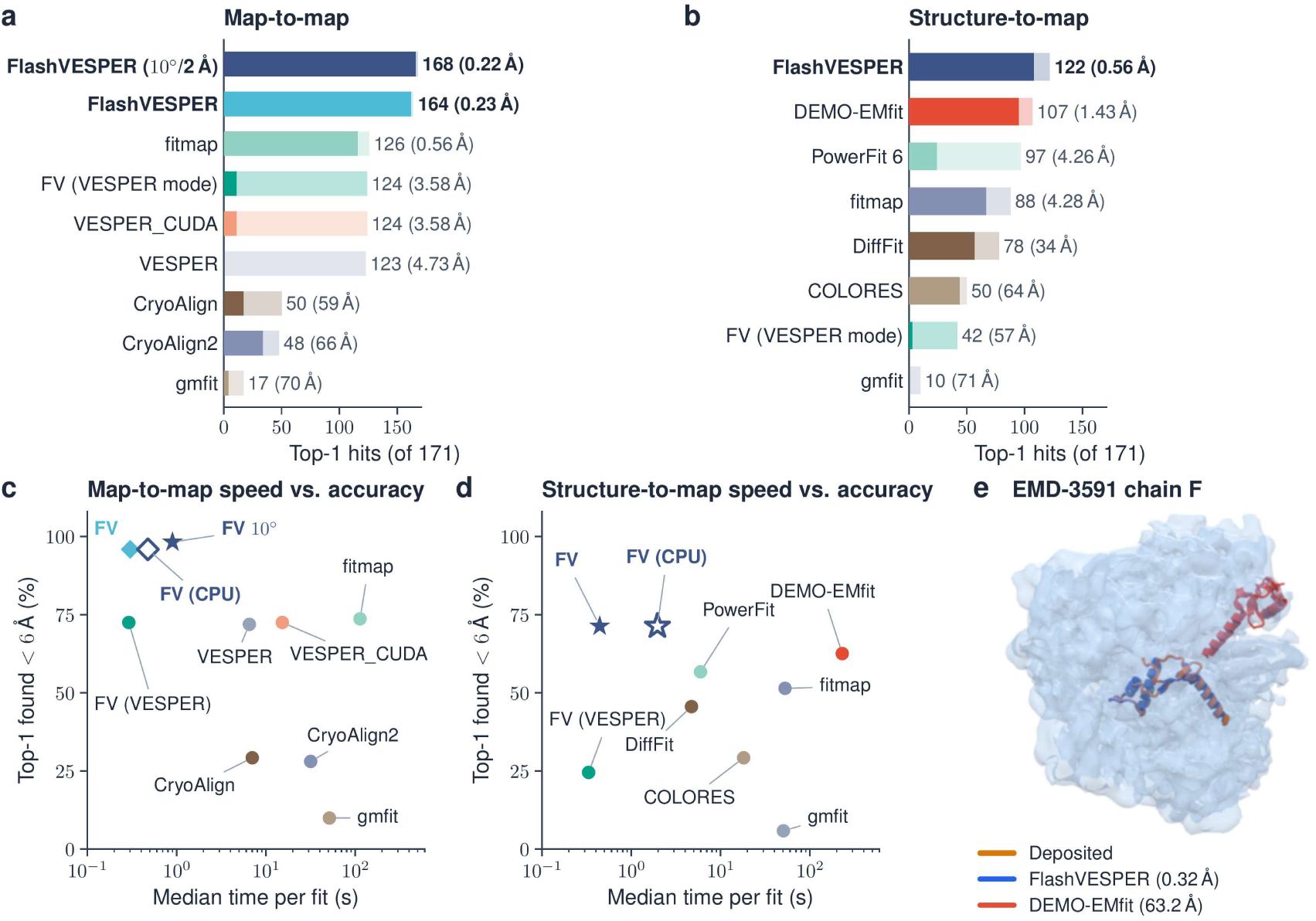
Map-to-map and structure-to-map fitting on the 57-chain VESPER benchmark (n = 171 cases per task). **a**, Map-to-map Top-1 hits within 2 Å (solid) and 6 Å (shaded); labels give the number found within 6 Å and the median RMSD in parentheses. FlashVESPER (VESPER mode) reproduces VESPER and VESPER_CUDA poses while accelerating runtime 52-fold; the three-stage FlashVESPER pipeline recovers 96% (164/171, 0.23 Å median) at default 30°/3 Å in 0.30 s and 98% (168/171, 0.22 Å) at 10°/2 Å in 0.90 s. **b**, Structure-to-map Top-1 hits: FlashVESPER (10°, mode B, 2.5 Å default probe) recovers 122/171 within 6 Å (108 within 2 Å, 0.56 Å median) in 0.44 s, ahead of DEMO-EMfit (107/171 in 230.36 s) and all other baselines. **c, d**, Trade-off between Top-1 success and median runtime per fit on map-to-map (**c**) and structure-to-map (**d**) tasks (FV, FlashVESPER GPU; FV (CPU), FlashVESPER on 48 CPU cores; FV (VESPER), legacy discrete mode; stars mark the 10° FlashVESPER configurations). **e**, Representative fit on EMD-3591 chain F (7.7 Å): FlashVESPER (blue) recovers the deposited chain (PDB 5N5Z, amber) to 0.32 Å RMSD in 0.46 s on GPU (0.29 Å in 2.21 s on 48 CPU cores), whereas DEMO-EMfit (red) misplaces it by 63.20 Å after 1,538.4 s (25.6 min).

On map-to-map alignment (Fig. 2a, c, Extended Data Table 1), FlashVESPER achieves 96% Top-1 recovery at its default 30° angular and 3 Å voxel spacing (164/171, 0.23 Å median RMSD). Tightening the angular step to 10° raises recovery to 98%, reaching 167/171 at 3 Å and 168/171 at 2 Å voxel spacing, with 95–97% of cases placed within 2 Å (0.22–0.23 Å median). By comparison, multi-start fitmap recovers 74%, and prior discrete gradient-vector baselines VESPER^33^ and VESPER_CUDA^14,34^ reach 72% and 73% (124/171, 3.58 Å median). Descriptor-based methods CryoAlign^26^ (29%), CryoAlign2^27^ (28%), and gmfit^29^ (10%) lose accuracy in multi-chain partial fitting, whereas FlashVESPER’s continuous three-stage pipeline cuts median error more than 15-fold relative to discrete vector alignment. FlashVESPER delivers this accuracy in a fraction of the runtime. A default fit finishes in 0.30 s on GPU and 0.48 s on CPU, while 10° fitting at 3 Å takes 0.46 s on GPU and 2.13 s on CPU (0.32 s and 0.64 s in fast mode) and 0.90 s at 2 Å on GPU. Relative to fitmap at 113.18 s per fit, default FlashVESPER runs 375-fold faster on GPU and 237-fold faster on CPU, while its legacy VESPER mode reproduces the 73% discrete baseline in 0.29 s versus 6.53 s for VESPER and 15.27 s for VESPER_CUDA.

Structure-to-map fitting is substantially more sensitive to neighboring-density interference and probe smoothing because idealized atomic models lack experimental noise and resolution roll-off (Fig. 2b, d). At default 10° sampling with mode B and the 2.5 Å atomic probe, FlashVESPER recovers 71% Top-1 hits (122/171 within 6 Å; 108/171 within 2 Å; 78% Top-10; 0.56 Å median RMSD), or 67% in fast mode. Across the eight maps at 3.9–14.1 Å outside the featureless 18.0 Å envelope map EMD-8541 (0/15 resolved), FlashVESPER resolves 78.2% of chains (122/156). This accuracy surpasses every evaluated baseline, including DEMO-EMfit^25^ (63%, 1.43 Å median), PowerFit 6^32^ (57%), fitmap (51%), DiffFit^39^ (46%), COLORES^30^ (29%), and legacy discrete VESPER mode (25%). In runtime, FlashVESPER completes a structure fit in 0.44 s on GPU and 1.96 s on CPU, dropping to 0.31 s on GPU and 0.61 s on CPU in fast mode. Compared with DEMO-EMfit at 230.36 s per fit, FlashVESPER runs 520-fold faster on GPU and 117-fold faster on CPU in exhaustive mode, or 379-fold faster in fast mode, while also outperforming GPU-accelerated PowerFit 6 (5.96 s) and DiffFit (4.73 s) in both accuracy and speed. On representative case EMD-3591 chain F at 7.7 Å resolution (Fig. 2e), FlashVESPER recovers the deposited helix to 0.32 Å RMSD in 0.46 s on GPU and 0.29 Å in 2.21 s on CPU, whereas DEMO-EMfit and COLORES misplace it by 63.20 Å in 1,538.4 s and 65.04 Å in 10.8 s, respectively. Across all benchmark tasks, GPU timings were measured on a single NVIDIA RTX 5090 GPU and CPU timings under a unified 48-core AMD EPYC 9654 server allocation.

### Ablations, hardware acceleration, and stage-wise runtime

To isolate how each component contributes to accuracy and speed, we ablated the vector objective, continuous refinement stages, and probe resolution across the 57-chain VESPER benchmark. Cumulative RMSD distributions show that discrete grid search hits an accuracy floor near half a 3 Å voxel (∼1.5 Å), leaving almost all hits outside 2 Å, whereas continuous refinement collapses median map-to-map error to ∼0.2 Å (Fig. 3a, c).

**Fig. 3.**
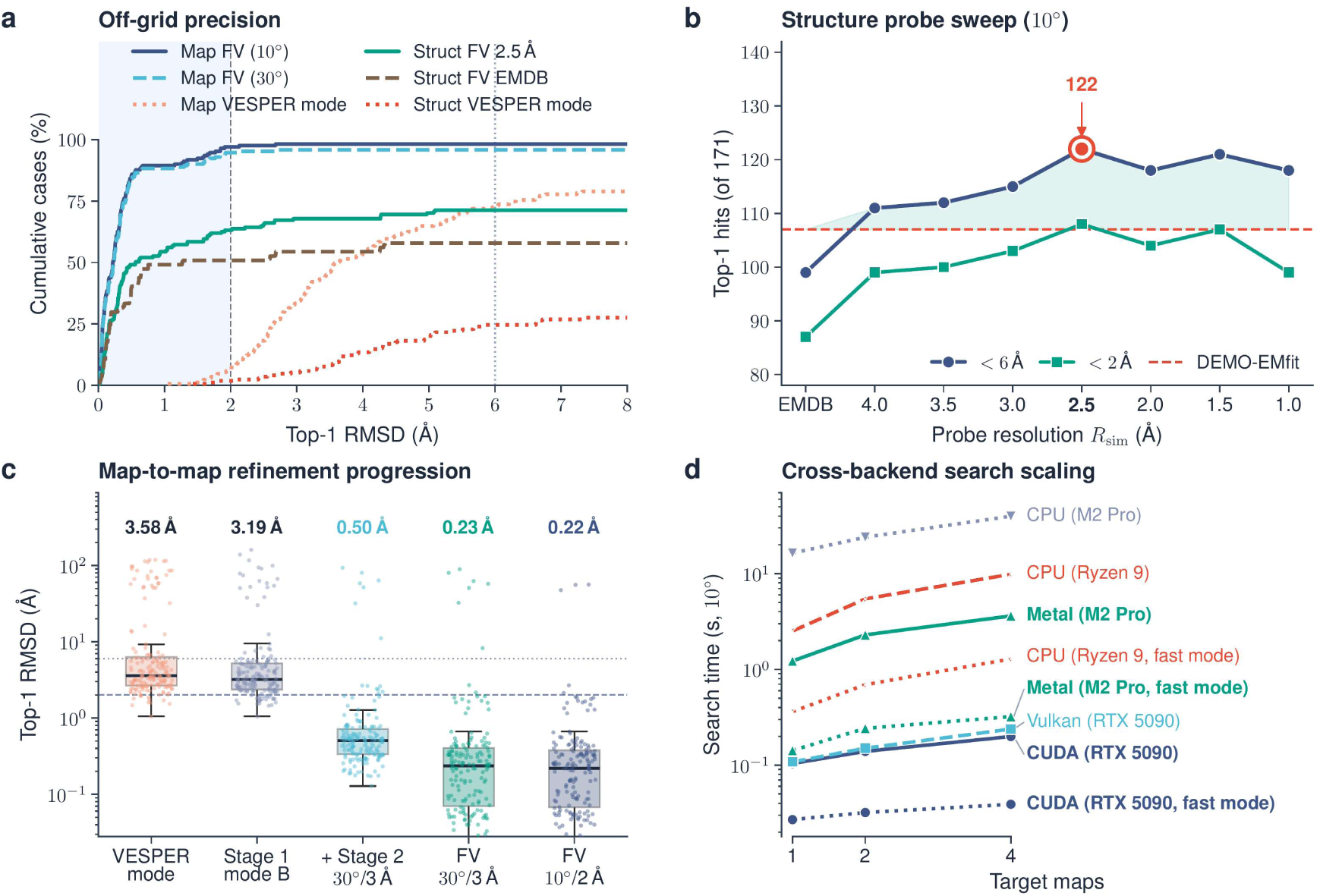
Mechanistic ablation of continuous refinement, probe sharpness, and cross-platform acceleration. **a**, Cumulative Top-1 RMSD distributions (n = 171; dashed and dotted lines mark the 2 Å precise and 6 Å found thresholds) comparing legacy discrete grid alignment (VESPER mode; 3.58 Å map median, 25% structure found) against three-stage continuous FlashVESPER (FV) optimization (0.22–0.23 Å map-to-map at 10°/2 Å and 30°/3 Å; 0.56 Å structure-to-map with the 2.5 Å probe, versus EMDB-reported probe resolutions). **b**, Simulated probe resolution sweep (10°, mode B; Top-1 hits within 6 and 2 Å) versus EMDB-reported resolutions (99 found) and DEMO-EMfit (107 found, dashed), peaking at 2.5 Å (122 found, 108 <2 Å, 0.56 Å median). **c**, Per-case Top-1 map-to-map RMSD progression (median annotated) from legacy VESPER mode (3.58 Å) and Stage 1 mode B (3.19 Å) to Stage 2 off-grid ascent alone (0.50 Å, 164/171) and full three-stage refinement (0.23 Å at 30°/3 Å, 164/171; 0.22 Å at 10°/2 Å, 168/171). At 10°, Stage 1 accounts for 92–97% of runtime, Stage 2 for 1–2%, and Stage 3 for 1–8%. **d**, Shared-rotation search runtime across 1, 2, and 4 target maps (10°) in exhaustive and fast modes on CUDA and Vulkan (RTX 5090), Apple Metal (M2 Pro), and CPU backends (Ryzen 9, 16 cores; M2 Pro, 12 threads). On EMD-17127/8ORJ at 5° (184,176 mode-C rotations), FlashVESPER (VESPER mode) finishes in 0.65 s wall time (0.37 s search, 2.03 μs per rotation) versus 66 s for VESPER_CUDA (101× end-to-end, 139× search).

Switching from mode V to mode B under identical discrete search conditions increases map-to-map recall from 124 to 142 cases (3.58 to 3.19 Å median RMSD) and nearly doubles structure-to-map recall from 42 to 77 cases (Fig. 1b, Extended Data Table 1). With continuous refinement enabled, mode B raises 30° structure recovery from 30% to 55% by removing long-range density gradients that pull vectors toward adjacent chains. Both continuous optimization stages contribute distinctly: Stage 2 off-grid gradient ascent alone eliminates voxel pinning (Fig. 1c) to achieve 0.50 Å median map-to-map RMSD (164/171 found, 157 within 2 Å) and 1.01 Å median structure-to-map RMSD (121/171 found, 108 within 2 Å; Fig. 3c). Adding Stage 3 deposited-map refinement^37^ sharpens precision roughly twofold further to 0.23 Å on maps (162 within 2 Å) and 0.56 Å on structures (122/171 found). Sweeping simulated atomic probe resolution from 4.0 to 1.0 Å revealed a monotonic accuracy gain peaking at **2.5 Å** (122/171 found; 108 within 2 Å; 0.56 Å median RMSD) before sampling artifacts on the 3 Å grid degraded precision below 2.0 Å (Fig. 1d, Fig. 3b, Extended Data Table 2).

Stage 1 evaluates thousands of orientations across a full 3D grid and is therefore limited primarily by GPU memory transfer speed rather than raw arithmetic (Extended Data Fig. 1a, Supplementary Note 1). Although PyTorch-based VESPER_CUDA^14,34^ established GPU FFT acceleration at 52 s search and 66 s wall time at 5° (277 μs per rotation), its latency reflects general deep-learning framework operator dispatch and host synchronization. Moving to a native C++/CUDA un-fused batched cuFFT^38,40^ implementation reduced 5° search to 0.85 s, yet still streamed intermediate 3D complex tensors back and forth across off-chip global memory. FlashVESPER applies IO-aware kernel fusion^41^ to combine volume rotation, 1D FFT passes, vector dot products, and on-chip translational peak finding across four fused passes, or five passes on larger or tiled grids. At 5°, search finishes in 0.37 s (2.03 μs per rotation) and total wall time reaches 0.65 s, running 2.3× faster than un-fused batched cuFFT and 139× faster in search, or 101× faster end-to-end, than PyTorch-based VESPER_CUDA (Fig. 3d). Built from a single cross-platform core spanning CUDA, Apple Metal, Vulkan, and multithreaded CPUs, FlashVESPER finishes four-map 10° searches in 0.20–0.24 s on an RTX 5090 GPU (0.025–0.039 s in fast mode) and 3.61 s on an Apple M2 Pro GPU (0.32 s in fast mode). On a 16-core Ryzen 9 CPU, a single-map 10° search in fast mode completes in 0.36 s (0.66 s wall time; 1.29 s across four maps).

Stage-wise profiling explains why global search dominates compute time while continuous refinement adds negligible overhead (Extended Data Fig. 1b–d, Extended Data Table 3). Stage 1 evaluates all sampled three-dimensional orientations (23,328 rotations at 10°; 864 at 30°) across the full 3D grid via FFTs, accounting for 92–97% of runtime at 10° (133–300 ms) and 53–80% at 30° (13–34 ms). By contrast, Stage 2 is independent of rotation count, optimizing only the top 128 candidate poses over 100 steps on the occupied query voxels in 1–6 ms (1–2% at 10°). Stage 3 restricts deposited-map refinement to the top 10 distinct poses. With the sharp 2.5 Å probe (Fig. 1d), each heavy atom samples a compact 2.16 Å neighborhood, finishing in 3–22 ms (1–8% at 10°) and avoiding the 29–74-fold larger neighborhood volume required under coarse 7.7–10.5 Å EMDB probe widths (Extended Data Fig. 1d). For fine angular searches below 20°, fast mode replaces the single dense sweep with a two-stage coarse-to-fine rotation scan and trimmed refinement steps, reducing Stage 1 at 10° to 19–55 ms (5.5–7.0× faster). For large libraries and very large volumes, asynchronous multi-query batching, batched refinement, fast mode, and overlapping spatial tiling further boost throughput up to 10.9-fold in exhaustive mode and 28.1-fold in fast mode while cutting peak GPU memory up to 38.2-fold with identical exhaustive poses (Extended Data Fig. 1e–g).

### Proteome-scale identification, partial-map retrieval, and experimental applications

To evaluate proteome-scale protein identification in unsegmented cryo-ET density^17–19^, we screened all 21,615 full-length proteins of the mouse AlphaFold proteome against the 4.7 Å in situ cryo-ET map of mouse radial spoke 3 (EMD-46494, PDB 9D2F; Fig. 4a, Extended Data Table 4). Four target regions were extracted around chains V, X, Y, and D, corresponding to MDH1, C10ORF53, AKAP14, and STYXL1. Screening all 86,460 region–model pairs finished in 11 min 35 s in fast mode (695.3 s; ∼124.3 pairs/s) and 30.0 min in exhaustive mode (1,801.6 s). FlashVESPER ranked the ground-truth protein first out of 21,615 candidates for MDH1 (*Z* = 30.61), AKAP14 (*Z* = 11.94), and STYXL1 (*Z* = 21.13), and placed C10ORF53 at rank 43 in fast mode (top 0.20%, *Z* = 10.29; rank 55 exhaustive, *Z* = 10.24; Fig. 4b). Structurally, C10ORF53 is a short helical hairpin of ∼100 structured residues flanked by disordered segments in full-length AlphaFold predictions, and its compact helix geometry recurs across unrelated proteome entries. FlashVESPER nevertheless elevates it into the top 0.2%, whereas previously published COLORES cross-correlation screens^19^ ranked these four targets at 94–107, 1, 875–897, and 2,666–2,823, respectively.

**Fig. 4.**
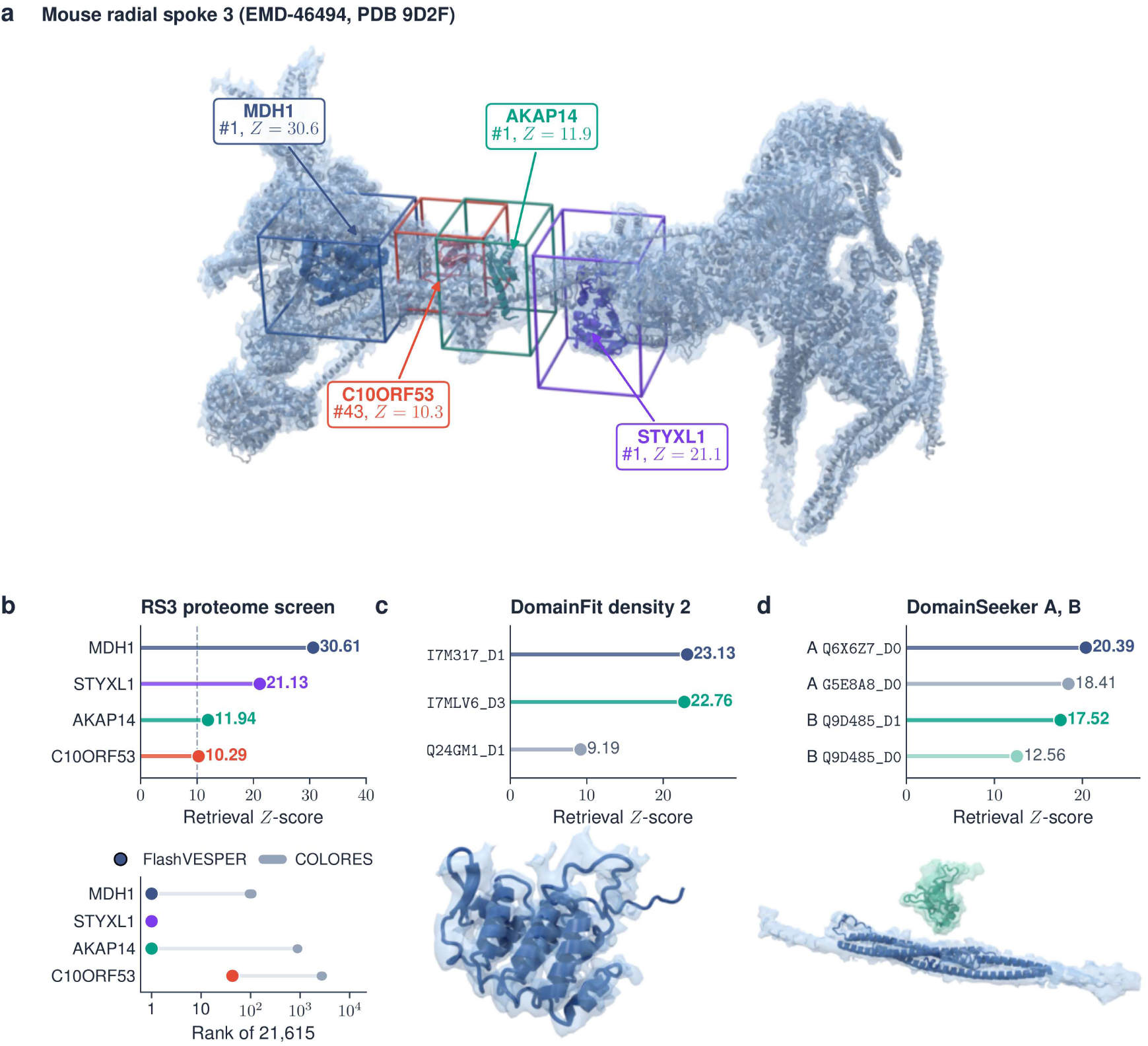
Proteome-scale and domain-level protein identification in cryo-EM and cryo-ET densities. **a**, Mouse radial spoke 3 (EMD-46494) overlaid with PDB 9D2F and the four evaluated target regions: MDH1 (chain V), C10ORF53 (chain X), AKAP14 (chain Y), and STYXL1 (chain D); callouts give the proteome rank of the ground-truth protein among 21,615 candidates and its Z-score. **b**, Top, proteome-wide retrieval Z-scores of the ground-truth proteins across 21,615 mouse AlphaFold structures (86,460 pairs in 11 min 35 s in fast mode, 30.0 min in exhaustive mode; dashed line, Z = 10), ranking 3/4 targets #1 and C10ORF53 #43 (Z = 10.29; top hit E9Q7M2, Z = 12.72). Bottom, FlashVESPER ranks (dots) compared with published COLORES rank ranges (grey)^19^. **c**, DomainFit density2 screening with the out-of-the-box 2.5 Å probe (365 domains in 7.8 s on GPU and 4.1 min on a 16-core CPU in fast mode), ranking both PACRG paralogs #1 (I7M317_D1, Z = 23.13) and #2 (I7MLV6_D3, Z = 22.76) over background (Z = 9.19); bottom, the I7M317_D1 placement. **d**, DomainSeeker densities A and B with the 2.5 Å probe (21 domains in 1.4 s on GPU and 29.8 s on a 16-core CPU in fast mode), ranking both annotated proteins #1 from density alone (Q6X6Z7_D0 on A, Z = 20.39 vs. 18.41; Q9D485_D1 on B, Z = 17.52 vs. 12.56); bottom, fits into density A (blue) and B (teal).

We next tested domain-level identification on segmented target maps using regenerated candidate libraries from DomainFit^17^ and DomainSeeker^18^ with FlashVESPER’s out-of-the-box default settings at 10°, mode B, and the 2.5 Å probe (Fig. 4c, d, Extended Data Table 4). On DomainFit density2, screening 365 predicted domains from 155 proteins finished in 7.8 s in fast mode on RTX 5090 (42.1 s in exhaustive mode) and 4.1 min (247.2 s) on a 16-core Ryzen 9 CPU in fast mode. FlashVESPER ranked both expected PACRG paralogs at rank 1 (I7M317_D1, *Z* = 23.13 in fast mode, 23.17 in exhaustive mode) and rank 2 (I7MLV6_D3, *Z* = 22.76 vs. 22.25), separated by 13.57 *Z*-units from rank 3 (*Z* = 9.19 vs. 9.46). On DomainSeeker neighboring densities A and B, screening 21 domains from density alone without crosslink restraints finished in 1.4 s in fast mode on GPU (5.4 s in exhaustive mode) and 29.8 s on a 16-core CPU. Both annotated proteins ranked first: Q6X6Z7_D0 ranked first on A (*Z* = 20.39 vs. 18.41 in fast mode; 20.23 vs. 19.27 in exhaustive mode), and Q9D485 domains occupied ranks 1–3 on B (*Z* = 17.52 in fast mode, 16.43 in exhaustive mode). Across both datasets, CPU and GPU Z-scores matched within < 5 × 10^−4^.

For partial-map database retrieval across 643 non-obsolete entries of the VESPER Partial Dataset^33^ at 7 Å and 30° (Fig. 5c, Extended Data Table 4), grid-adaptive mode B at 5.25/14.0 Å finished in 132.2 s in fast mode and 164.1 s in exhaustive mode on one RTX A6000 GPU. It retrieved a same-class homolog at rank 1 for all four subcomplex queries, namely V-ATPase *V*_o_, 26S proteasome regulatory particle, PikAIII, and ClpB–ClpP, achieving 25/41 first-tier same-class recall (6/14, 11/19, 4/4, and 4/4). Both full-complex targets highlighted in the 2021 study ranked first in fast mode: EMD-8726 for V-ATPase (*Z* = 12.80; #1 in exhaustive mode, *Z* = 13.41) and EMD-3537 for the 26S proteasome (*Z* = 37.42; #2 in exhaustive mode, *Z* = 37.47). These hits matched two-reference 3 Å/10° pairwise alignments completed in 1.29 s and 1.49 s in fast mode, or 5.09 s and 3.13 s in exhaustive mode (Fig. 5a, b). Controlled ablations on the same 643 maps confirmed why scaling the filter band above 4 Å is essential. Keeping fixed 3/8 Å widths at 7 Å introduced sampling artifacts that lowered first-tier recall to 15/41 in exhaustive mode and 17/41 in fast mode, demoting EMD-8726 and EMD-3537 to ranks 171 and 104. Unfiltered mode V vectors instead recovered 22/41 first-tier hits, placing EMD-8726 at rank 11 with refinement or rank 1 discretely and EMD-3537 at rank 2.

**Fig. 5.**
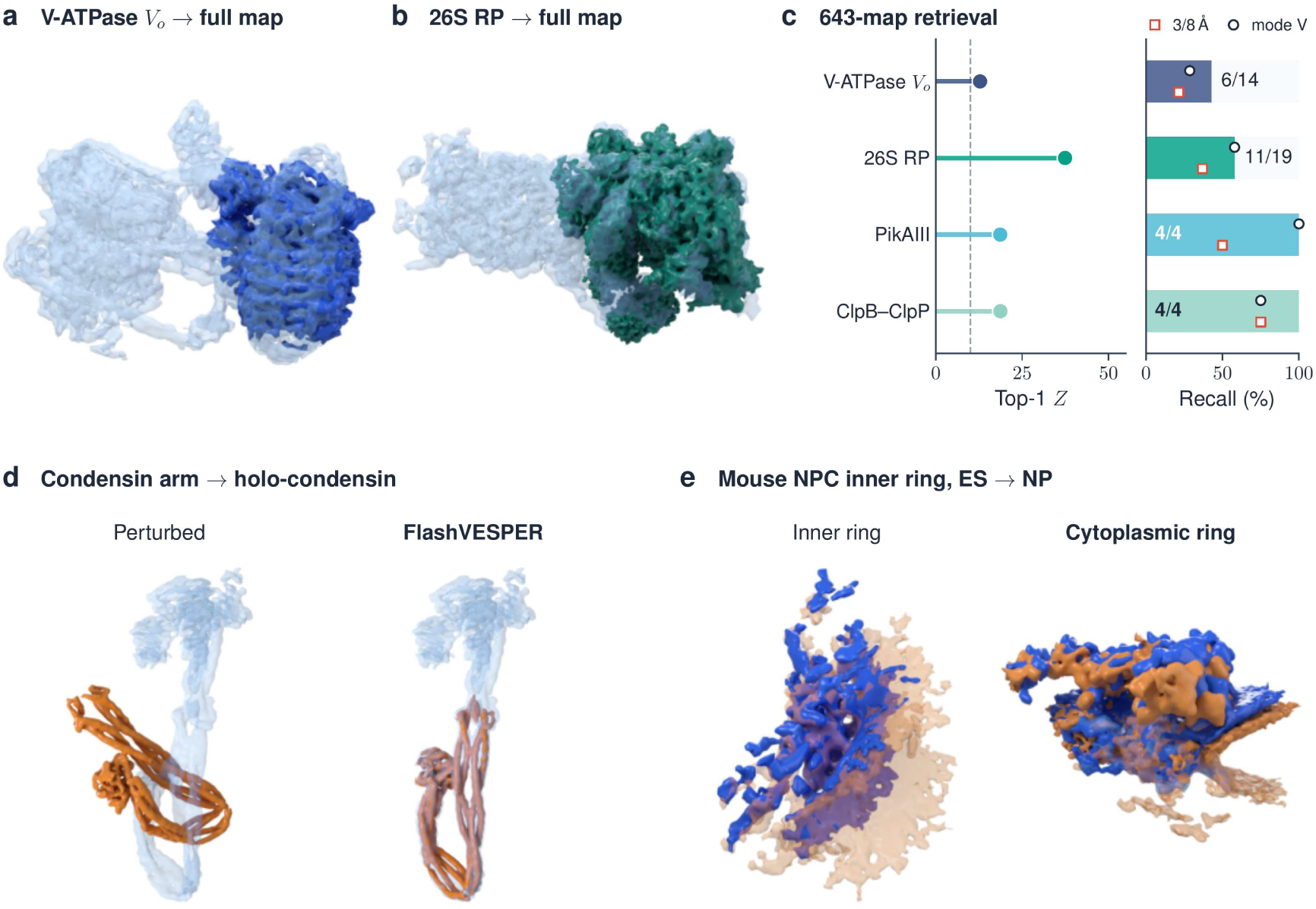
Partial-map retrieval and experimental focused-map and cryo-ET alignment. **a, b**, Placement of V-ATPase V_o_ (EMD-8409, blue) in full V-ATPase (EMD-8726; **a**) and 26S proteasome RP (EMD-8675, teal) in full 26S proteasome (EMD-3537; **b**) from two-reference 3 Å/10° pairwise fits (Z = 31.41 and 69.03; 1.29 s and 1.49 s in fast mode, 5.09 s and 3.13 s in exhaustive mode). Both pairwise fits rank the full complex #1. **c**, Retrieval across 643 partial-map database entries (7 Å/30°, grid-adaptive mode B at 5.25/14.0 Å; 132.2 s in fast mode, 164.1 s in exhaustive mode on one RTX A6000 GPU; dashed line, Z = 10): Top-1 Z-scores (left) and first-tier same-class recall (right; 25/41 with grid-adaptive mode B bars versus 15/41 at fixed 3/8 Å squares and 22/41 under mode V circles). Top-1 hits in fast mode were EMD-8726 (12.80), EMD-3537 (37.42), EMD-5649 (18.64), and EMD-2557 (18.69). **d**, Condensin arm (EMD-10947, orange) fitted into holo-condensin (EMD-10951) from a perturbed start (left) and after FlashVESPER optimization (right; 1.93–2.01 s at 30°; 0.006–0.068 Å RMSD across perturbations versus 1.34– 11.0 Å for discrete search alone). **e**, Cross-state mouse nuclear pore complex inner-ring alignment between embryonic stem cells (ES; EMD-52154, blue) and neural progenitors (NP; EMD-52160, orange; 0.28–0.32 s at 30° in exhaustive mode; 0.45–0.46 s at 10° in fast mode), lifting correlation from 0.294 to 0.685 (left) and resolving a ∼23 Å inward cytoplasmic-ring shift (right).

Finally, on experimental focused single-particle and subtomogram averages (Fig. 5d, e, Extended Data Table 4), FlashVESPER docked the focused condensin arm EMD-10947 into holo-condensin EMD-10951^42^ in 1.93–2.01 s at 30°. Optimization recovered the deposited frame within 0.006–0.068 Å RMSD across perturbations versus 1.34–11.00 Å for discrete search. Across differentiating mouse nuclear pore complex inner rings from embryonic stem cells (EMD-52154) and neural progenitors (EMD-52160)^43^, FlashVESPER converged in 0.28–0.32 s at 30°, lifting real-space correlation from 0.294 to 0.685 and recapitulating the ∼23 Å inward cytoplasmic-ring shift. On a polymeric filament (Extended Data Fig. 2), FlashVESPER fitted the PDB 8ZPR octamer into the longer EMD-60352 glutamate 5-kinase filament^44^ in 0.70 s in fast mode and 5.0 s exhaustively on Apple M2 Pro. Pose 1 recovered the deposited frame at 0.00 Å Cα RMSD, while further high-scoring poses shifted the octamer 43 Å toward both ends to occupy extra unmodeled density.

## Discussion

FlashVESPER bridges global exhaustive orientation search and sub-Ångström continuous refinement for cryo-EM map fitting and proteome-scale identification across both GPUs and multi-core CPUs. Treating exhaustive 3D FFT search as a memory-transfer-limited problem and eliminating intermediate GPU memory transfers accelerates discrete alignment across CUDA, Apple Metal, Vulkan, and CPU backends. Pairing uniform spherical sampling with mode-B band-pass gradient vectors, sharp 2.5 Å atomic probes, and two-stage off-grid optimization raises Top-1 accuracy to 96–98% on maps and 71% on atomic structures. FlashVESPER achieves the highest accuracy across evaluated benchmarks while running over two orders of magnitude faster on identical multi-core CPUs and on GPUs. This speed brings sub-second interactive global fitting into UCSF ChimeraX on laptops and desktop workstations and reduces proteome-wide cryo-ET screening to 11.6 min.

Unit-vector alignment relies on informative density gradients above a map contour threshold^33^. Consequently, atomic-model placement requires discernible secondary-structure features, whereas heavily smoothed low-resolution tomograms benefit from wider passbands. By turning global exhaustive search and continuous off-grid refinement into a sub-second operation, FlashVESPER provides a general foundation for integrative multi-subunit assembly, flexible refinement, and routine proteome-scale interpretation of cryo-EM and in situ cryo-ET densities.

## Methods

### Unified mathematical notation and map preprocessing

Throughout, *I*_ref_ and *I*_qry_ denote the as-deposited floating-point reference and query cryo-EM density volumes at their original voxel spacings, with user-supplied or EMDB author-recommended contour thresholds *t*_ref_ and *t*_qry_. After zeroing sub-threshold voxels via *M*(***x***^’^) = *I*(***x***^’^) when *I*(***x***^’^) > *t* and 0 otherwise, each volume is resampled onto a uniform cubic grid of spacing *w* ∈ {2,3,7,10} Å (default *w* = 3.0 Å) and edge length *N* with origin ***o*** ∈ ℝ^3^ via separable Gaussian interpolation^33^. Let ***c*** ∈ ℝ^3^ denote the geometric centroid of active query grid points Ω_qry_. For atomic coordinate inputs, hydrogens and solvent are stripped and heavy atoms of mass *m*_a_ are deposited onto a simulated density map with isotropic Gaussian width *σ*_sim_ = *R*_sim_/(2√3) at default simulated resolution *R*_sim_ = 2.5 Å prior to vector construction.

### Grid-adaptive band-pass Difference-of-Gaussians unit vector representation

FlashVESPER supports six objective modes: DoG band-pass unit gradient vectors as default mode B^36^, original mean-shift unit gradient vectors as mode V^33^, cross-correlation C, zero-mean Pearson correlation P, Laplacian-filtered correlation L, and binary voxel overlap O. In mode B, let G_σ_(*r*) = (2*π*)^−3/2^*σ*^−3^exp(−*r*^2^/(2*σ*^2^)) denote the unit-integral 3D Gaussian kernel of width *σ*. Using unit-integral normalization ensures that the zero-frequency response of the Difference-of-Gaussians filter G_σ1_ − G_σ2_ vanishes identically, eliminating background slope bias inside uniform-density regions. At every active grid node ***x***, the analytical band-pass gradient vector ***g***_B_(***x***) and normalized unit vector ***v̂***_*B*_(***x***) are evaluated directly over thresholded deposited-map voxels ***x***^’^ within a 4*σ* window via separable 1D axis passes:

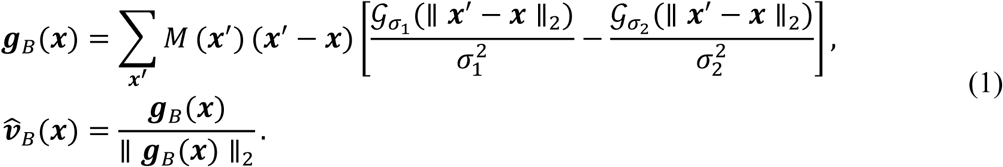

To match the spatial passband to the cubic search grid spacing *w*, FlashVESPER sets the narrow and wide Gaussian widths automatically via

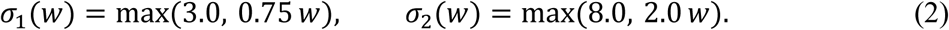

This rule separates two physical regimes while keeping the octave ratio *σ*_2_/*σ*_1_ = 8/3 fixed:

1. *Fine-grid regime (w* ≤ 4 Å*), including the default w* = 3 Å: the floor (*σ*_1_, *σ*_2_) = (3.0, 8.0) Å isolates secondary-structure ridges such as α-helices and *β*-sheets and attenuates >8 Å subunit envelopes, preventing neighboring chains from deflecting gradients across interfaces in crowded complexes.
2. *Coarse-grid regime (w* > 4 Å*), such as 5.25/14.0 Å at w* = 7 Å: setting *σ*_2_(*w*) = 2*w* = λ_Nyq_, where *λ*_Nyq_ is the grid Nyquist wavelength, and 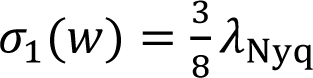 places the Fourier-space gradient transfer function peak 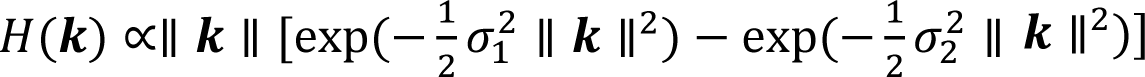 near 0.48 *f*_Nyq_ at *λ*_peak_ ≈ 4.2 *w* and attenuates Nyquist-frequency energy *f*_Nyq_ = (2*w*)^−1^ by ∼24 dB. This suppresses high-frequency aliasing on coarse grids while preserving domain-scale structural contrast for low-resolution archive retrieval; users may additionally override the band, such as 12/30 Å, for heavily low-pass cryo-ET tomograms.

### IO-aware GPU kernel fusion

Un-fused GPU implementations of exhaustive 3D FFT rotational correlation are strictly **memory-bandwidth bound rather than compute-bound**: even in a native C++/CUDA^38^ unfused batched cuFFT^40^ pipeline, separate kernels must rotate the *N*^3^ grid, invoke standalone library 3D cuFFT routines that stream full 3D complex 3-vector tensors back and forth across off-chip global GPU HBM between transform axes, accumulate the 3-vector spectral inner product in global memory, execute an inverse 3D FFT with additional HBM passes, and reduce translational peaks. Given the low arithmetic intensity per loaded byte, repeated 3D tensor round-trips saturate off-chip HBM bandwidth (Extended Data Fig. 1a, Supplementary Note 1).

**FlashVESPER** applies IO-aware kernel fusion^41^ to cut intermediate 3D complex tensor round-trips to global GPU HBM, restructuring the rotational FFT search into **four fused device-resident memory passes** per auto-tuned batch of 16–32 rotations whenever shared memory holds a full *yz*-plane, falling back to five passes on larger grids and tiled volumes:

1. *Bounding-sphere rotation fused with forward 1D FFTs along z and y*: Threads are launched strictly over the active query bounding box, skipping zero regions outside the circumscribed ball and executing forward 1D transforms along both *z* and *y* inside registers and shared memory before writing once, or splitting into separate *z* and *y* kernels when shared memory limits require.
2. *Joined x-axis spectral correlation*: Forward 1D FFT along *x*, complex conjugate dot-product accumulation across all three vector components ***v̂***_ref_ · ***v̂***_qry_ against the cached reference spectrum in single precision or optional half precision on CUDA, Metal, and Vulkan, and immediate inverse 1D FFT along *x* while each spectral pencil resides in registers/SRAM.
3. *Inverse 1D FFTs along y and z with line-max reduction*: On-chip inverse 1D transforms along *y* and *z* combined with shared-memory per-line maximum reduction, splitting into separate inverse *y* and *z* kernels when shared memory limits require.
4. *Block-wide argmax compaction*: Parallel reduction over line maxima to identify the optimal periodic shift ***t*** ∈ ℤ^3^ and maximum score *S*_FFT_(***R***_i_, ***t***), transferring compact peak records to the host only once per 4,096 rotations.

Runtime kernel specialization for exact grid edge *N* keeps register footprint and shared-memory bank layout optimal, while alternating dual GPU streams overlap consecutive passes across rotation batches.

### Stage-by-stage algorithmic formulation

#### Stage 1: Super-Fibonacci SO(3) sampling and kernel-fused FFT global search

For angular step *A*, defaulting to 30° for map-to-map and screening and 10° for fine structure fitting, FlashVESPER replaces redundant Euler triples with *N*_R_ = round(360^2^ ⋅ 180/*A*^3^) rotations uniformly distributed on *SO*(3) via Alexa’s super-Fibonacci spiral^35^ with irrational constants *φ* = √2 and *ψ* ≈ 1.533751, satisfying *ψ*^4^ = *ψ* + 4:

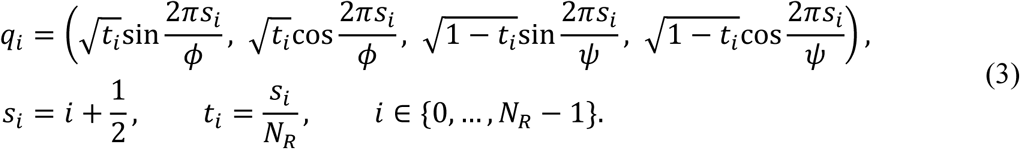

Candidate maxima from the four or five fused kernel passes are ranked and filtered by quaternion and translation deduplication at 30° angular and 1-voxel spatial exclusion to retain the top *K*_1_ = 128 distinct global poses (Supplementary Note 2, Supplementary Algorithm 1). In optional single-pair fast mode, fine angular searches (*A* < 20°) preserve the full search voxel spacing *w* while using half-precision GPU reference spectra on CUDA, Metal, and Vulkan and a two-stage coarse-to-fine rotation schedule: a global scan at *A*_coarse_ = clamp(2.5*A*, 22°, 30°) establishes unbiased *SO*(3) background Z-score statistics and selects up to 64 deduplicated coarse basins per map, or 48 for *A* < 7°, which are locally refined at spacing *A* within angular radius 0.65 *A*_coarse_ using Voronoi-deduplicated local super-Fibonacci neighborhoods that assign each fine orientation to its nearest basin. Single-pair fast mode also bounds Stage 2 ascent to 64 candidates and 60 steps and Stage 3 L-BFGS to 25 iterations on a trimmed reserve pool of min(*K*_2_ + 4, 2*K*_2_) poses, retaining exact atom-centered Gaussian evaluation on GPUs while pre-convolving cropped CPU atomic fits (*σ*_sim_/*w*_dep_ ≥ 0.45) into a 4× 4× 4 cubic B-spline field.

#### Stage 2: Off-grid continuous vector ascent

Discrete grid search exhibits a half-voxel accuracy ceiling (∼1.5 Å at *w* = 3 Å). Furthermore, directly interpolating a grid of sparse unit vectors shrinks interior vector magnitudes (ǁ ***f*** ǁ_2_< 1), biasing local optimization back toward grid vertices. For each active query voxel coordinate ***x***_k_ ∈ Ω_qry_ centered at ***r***_k_ = ***x***_k_ − ***c*** with query unit vector 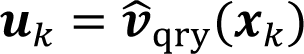, transformed pose coordinates ***p***_k_(***R***, ***s***) = ***Rr***_k_ + ***s*** fall within reference grid cell ***l***_k_ = ⌊(***p***_k_ − ***o***)/*w*⌋ at fractional offset ***g***_k_ ∈ [0,1)^3^ with trilinear corner weights *w*_c_(***g***_k_) for *c* ∈ {0, … ,7}. FlashVESPER removes grid pinning by renormalizing the interpolated reference vector 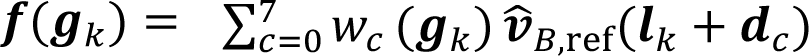 to unit length while weighting by active-corner support 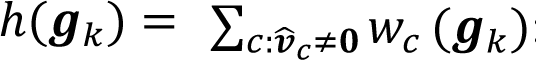:

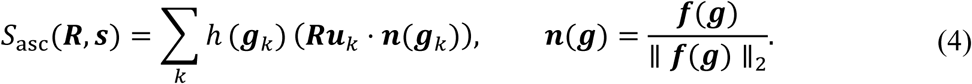

All *K*_1_ = 128 candidates are optimized over *T*_asc_ = 100 steps of cosine-decayed gradient ascent with exact analytical spatial and body-frame rotational derivatives before merging converged poses within 5° and one search voxel (Supplementary Algorithm 2).

#### Stage 3: Deposited-map L-BFGS refinement

The top *K*_2_ = 10 unique surviving poses, supplemented by a reserve pool to maintain 10 distinct outputs after post-refinement merging, enter *T*_ref_ = 40 iterations of quasi-Newton L-BFGS optimization^37^ directly on the original deposited map *I*_ref_ at its original voxel spacing (Supplementary Algorithm 3). For atomic queries, heavy atoms *k* with atomic mass weights *w*_k_ accumulate Gaussian-weighted reads over reference voxels ***j*** inside the spherical 3*σ*_sim_ neighborhood ℬ_3σsim_(***p***_k_):

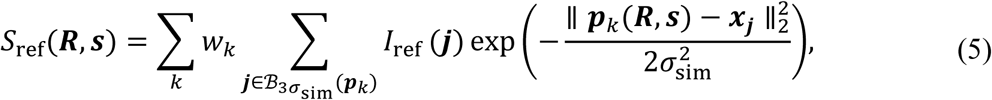

while for map-to-map queries, thresholded query voxels directly evaluate trilinearly interpolated deposited reference densities *S*_ref_(***R***, ***s***) = ∑_k_ *w*_k_ *Ĩ*_ref_(***p***_k_(***R***, ***s***)). Exact chain-rule gradients with respect to three translations and three center-anchored body Euler angles drive bounded L-BFGS updates. Retrieval Z-scores remain anchored to Stage 1 orientation statistics so Stage 3 refines coordinates without distorting database rankings.

### Implementation, database screening, and spatial tiling

FlashVESPER compiles a single C++ core across CUDA, Apple Metal, Vulkan compute shaders, and multithreaded CPU backends, serving command-line workflows, Python pipelines, and the UCSF ChimeraX plugin^24^, defaulting to the three-stage mode-B pipeline while also providing the legacy discrete VESPER mode. For large library search, sparse vector fields, grid metadata, and deposited volumes are pre-indexed. During multi-query screening (Supplementary Algorithm 4), reference targets sharing grid dimensions are grouped so query rotations and forward transforms are evaluated once against half-precision reference spectra, changing Z-scores by <0.003 relative to full precision. Per-rotation maxima are sorted and partitioned by 1D single-linkage clustering at 20% of the score range; the mean *μ*_bg_ and standard deviation *σ*_bg_ of the largest cluster define *Z* = (*S*_max_ − *μ*_bg_)/*σ*_bg_^33^, followed by full-precision Stage 2 and Stage 3 refinement of top hits.

During multi-query screening, cohort batching overlaps host query preparation with GPU execution, reuses cached reference spectra, and packs Stage 2 and Stage 3 passes across queries while preserving bit-identical exhaustive poses. In database search, optional fast mode preserves the database voxel spacing while combining single-precision host query simulation, resampling, and DoG vector construction with lossless FFT-friendly upward grid padding (up to 1.25×, eliminating prime-11 and prime-13 radices above 16) to merge compatible entries into shared multi-map FFT cohorts. For fine angular steps (*A* < 20°), it screens all entries at *A*_coarse_ = clamp(2.2*A*, 22°, 30°) and applies Voronoi-deduplicated fine-*A* refinement (0.65 *A*_coarse_ radius, 64 basins) to the top max(4*K*_2_, 24) Z-score targets per query, passing Stage-1 half-precision peaks directly into bounded Stage 2 ascent (64 candidates, 60 steps) and Stage 3 L-BFGS (25 iterations) without redundant single-precision FFT rescoring. For large volumes, optional haloed spatial tiling partitions periodic translation grids into core tiles padded by the query radius so boundary correlations and recovered poses match untiled search.

### Benchmark datasets and evaluation protocols

#### Evaluation environments

Single-pair fitting, multi-query batching, spatial-tiling, and GPU baseline runs for VESPER_CUDA, PowerFit 6, DiffFit, and CryoAlign ran on an AMD Ryzen 9 9955HX / NVIDIA RTX 5090 workstation, with Apple M2 Pro Metal/CPU measured for cross-hardware portability and CPU DomainFit and DomainSeeker runs timed on the 16-core Ryzen 9 CPU. All CPU baselines in the 57-chain VESPER benchmark, namely CPU FlashVESPER, DEMO-EMfit^25^, ChimeraX fitmap^24^, Situs COLORES^30^, VESPER^33^, CryoAlign2^27^, and gmfit^29^, ran under unified 48-core allocation on AMD EPYC 9654 institutional Linux cluster nodes. Database screening and experimental map-to-map case studies ran on dual NVIDIA RTX A6000 workstations, using two GPUs for RS3 proteome screening and the fixed 3/8 Å and mode-V 643-map ablations, and one GPU for grid-adaptive 643-map partial retrieval and all remaining A6000 runs. DomainFit and DomainSeeker 2.5 Å runs were collected on RTX 5090 and Ryzen 9, and the EMD-60352/8ZPR filament fit ran on Apple M2 Pro Metal.

#### The 57-chain VESPER benchmark and baseline settings

57 protein and nucleic-acid chains across 9 EMDB maps (EMD-9515, 3.9 Å; EMD-3238, 4.1 Å; EMD-3802, 4.4 Å; EMD-6476, 6.1 Å; EMD-3340, 7.2 Å; EMD-3591, 7.7 Å; EMD-8706, 10.5 Å; EMD-8104, 14.1 Å; EMD-8541, 18.0 Å), each tested across three random initial frames (*n* = 171 cases per task). Map queries use segmented chain densities at the target contour; structure queries use origin-centered atomic chains. All compared methods ran in isolated subprocesses using author-recommended defaults and unified world-frame pose evaluation, measuring non-superposed heavy-atom or backbone RMSD against deposited chains and identical symmetric copies (<6 Å found, <2 Å precise). Specifically, ChimeraX fitmap ran 1,000 random initial placements simulating structures at the map’s reported resolution; PowerFit 6 ran on CUDA at 10° angular sampling with default Laplace pre-filtering and core-weighted masking; Situs COLORES ran at default 30° angular steps with Powell off-grid refinement, selecting cross-correlation below 10 Å and Laplacian above; DEMO-EMfit ran in rigid-body mode using deep-learning backbone map extraction, global FFT exploration, and real-space refinement; DiffFit ran 10 × 100 random initializations per case on CUDA with Q-score ranking; gmfit ran Gaussian-mixture alignment; and CryoAlign and CryoAlign2 ran keypoint cloud registration, with CryoAlign2 executed via its parallel CPU release. PowerFit 6, DEMO-EMfit, DiffFit, and COLORES accept only atomic structure queries and therefore appear in the structure-to-map benchmark only. For CryoAlign (168/171 ok) and CryoAlign2 (167/171 ok), failed and timed-out cases count as ∞ in overall median RMSD, and reported total wall time for CryoAlign2 (1.82 h) includes the 4 timed-out runs (1.30 h across 167 completed runs).

#### Proteome and domain identification

Mouse radial spoke 3 (EMD-46494, contour 0.0037) was evaluated using four cuboid ROIs extracted around PDB 9D2F chains V, X, Y, and D, corresponding to MDH1, C10ORF53, AKAP14, and STYXL1, with +8 Å coordinate padding against all 21,615 whole-protein models of the mouse AlphaFold DB v4 proteome across 57 shards (3 Å grid, 30° step, 4 Å probe, mode B, Stage 2 ascent on, Stage 3 L-BFGS off; exhaustive and fast modes). DomainFit density2 (contour 0.886, 365 predicted domains across 155 available AlphaFold DB v6 structures) and DomainSeeker densities A and B (contour 0.002, 21 domains from 10 proteins) were screened out of the box at default settings (3 Å grid, 10° step, 2.5 Å probe, mode B, Stage 2 and Stage 3 enabled) on both CUDA and CPU.

#### Partial-map retrieval and real-map fitting

From the 645-entry VESPER Partial Dataset, two obsolete entries (EMD-8834, EMD-4138) were excluded and 643 maps were indexed at EMDB primary contours, or *μ* + 3*σ* for four entries lacking numeric contours (EMD-9559, 9560, 9562, 9563), at 7 Å and 30° using grid-adaptive mode B (5.25/14.0 Å default; one RTX A6000 GPU, self-hit excluded, exhaustive and fast modes), alongside controlled 7 Å ablations at fixed 3/8 Å mode B and unfiltered mode V on the identical 643 maps across two RTX A6000 GPUs. Condensin (EMD-10947, contour 0.45 → EMD-10951, contour 0.05) and mouse NPC inner ring (EMD-52154, contour 0.30 → EMD-52160, contour 0.25; 10.728 Å grid, 12/30 Å band) alignments were timed across replicate runs after a warm-up pass in both exhaustive and fast modes. The EcGK filament case fitted the complete PDB 8ZPR octamer into EMD-60352 (author contour 0.05) at 3 Å, 10°, mode B, with the 2.5 Å atomic probe and both continuous stages enabled, on Apple M2 Pro Metal.

## Supplementary Information

Extended Data Figs. 1–2, Extended Data Tables 1–4, and Supplementary Notes 1–2 with Supplementary Algorithms 1–4 are provided in the Supplementary Information.

## Acknowledgements

This work was partly supported by the National Institutes of Health (R35GM158267, R21AI187928) to DK and the National Science Foundation (IIS2211598, DMS2151678, DBI2146026 and DBI2422620 to DK and DBI2433490 to GT).

## Author Contributions

S.L. conceived, designed, and implemented FlashVESPER, its cross-platform GPU and CPU backends, the database screening engine, and the UCSF ChimeraX plugin, and performed the benchmarks and analyses. H.Z. developed the PyTorch-based VESPER_CUDA implementation and assisted in curating benchmark and application datasets. G.T. contributed to UCSF ChimeraX plugin development and guided algorithmic validation and benchmark design. D.K. conceived and supervised the project and guided study design and manuscript preparation. All authors reviewed and edited the manuscript.

## Data Availability

All benchmark structures, EMDB accession lists, ROI coordinates, and processed summary tables will be deposited publicly alongside public EMDB/RCSB/AlphaFold entries (EMD-3238– 9515, EMD-46494, PDB 9D2F, EMD-60352, PDB 8ZPR).

## Code Availability

FlashVESPER is available at GitHub (https://github.com/kiharalab/FlashVESPER) and the UCSF ChimeraX Toolshed (https://cxtoolshed.rbvi.ucsf.edu/apps/chimeraxflashvesper).

