## Supplementary Information for "Sub-Ångström Global and Partial Cryo-EM Fitting and Proteome-Scale Search via FlashVESPER"

*Corresponding author, Email: dkihara@purdue.edu

### Extended Data and Supplementary Notes

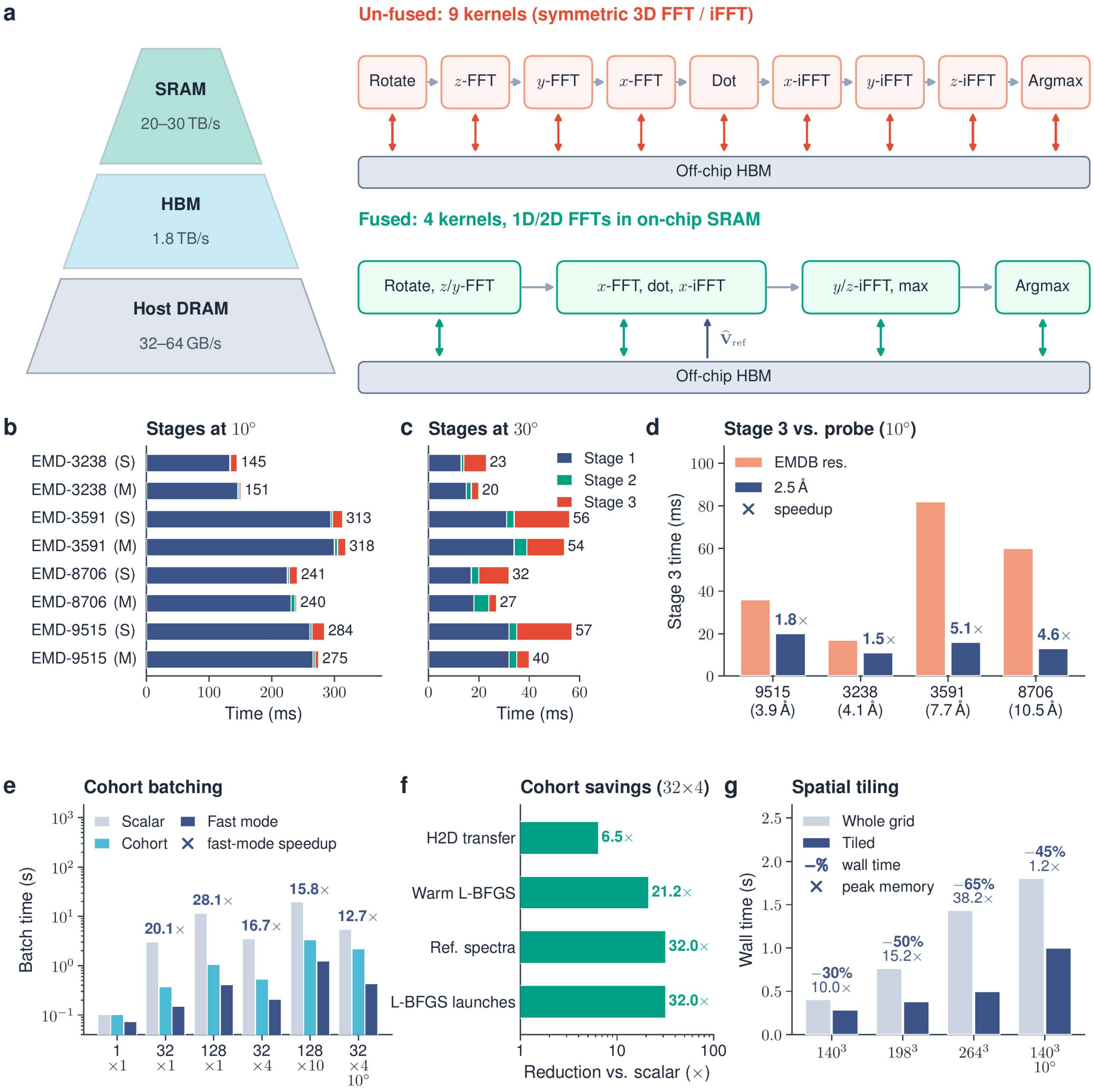



***Extended Data Fig. 1. GPU memory hierarchy, IO-aware four-pass kernel fusion, three-stage runtime breakdown, and database scaling.*** ***a**, Left, GPU memory bandwidth hierarchy; right, symmetric un-fused 9-kernel 3D FFT and inverse FFT correlation versus FlashVESPER’s 4-kernel IO-aware fusion in on-chip SRAM (0.37 s search at 5°, 2.3× faster than batched cuFFT and 139× faster than VESPER_CUDA; the fused correlation kernel reads the pre-cached reference spectrum* $\hat{\mathbf{V}}_{\mathrm{ref}}$ *from HBM, detailed in Supplementary Note 1). **b, c**, Per-stage runtime breakdown in ms on representative structure-to-map S fits with the 2.5 Å probe and map-to-map M fits from the 57-chain VESPER benchmark at 10° (**b**; Stage 1 accounts for 92–97%) and 30° (**c**; 53–80%). **d**, Stage 3 deposited-map L-BFGS runtime at 10° with the sharp 2.5 Å probe versus EMDB-reported probe widths, with annotations giving the 2.5 Å speedup. **e**, Cohort batching across 1× 1 to 128× 10 query × target workloads at 30° unless marked 10°, achieving up to 28.1× speedup in fast mode over scalar loops and 10.9× in exhaustive mode. **f**, Fold reductions for*

*32× 4 cohort batching versus scalar execution across H2D transfer, warm L-BFGS time, reference-spectrum builds, and L-BFGS kernel launches.* ***g***, *Haloed spatial tiling wall time and peak GPU memory reduction, achieving up to -65% wall time and 38.2× lower peak memory at* $264^3$.

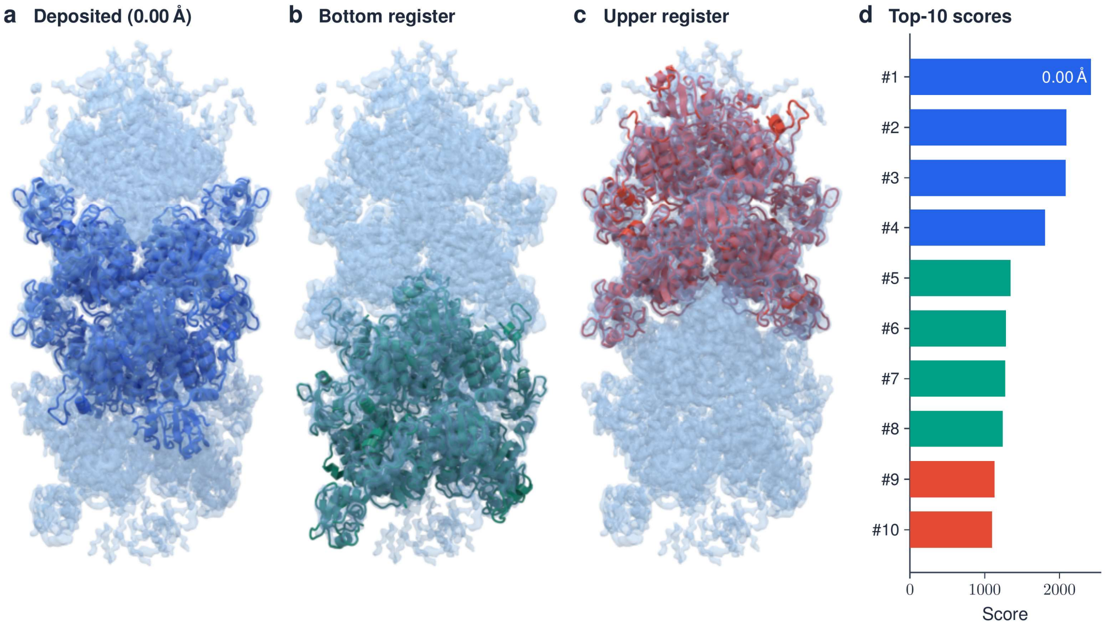



***Extended Data Fig. 2. Multiple high-scoring registers of the EcGK filament. a–c***, *FlashVESPER placements of the complete PDB 8ZPR octamer in EMD-60352 at author contour 0.05 and 2.76 Å reported resolution (0.70 s in fast mode and 5.0 s in exhaustive mode on Apple M2 Pro Metal) under a shared camera, one register per panel.* ***a***, *Deposited register at pose 1 (0.00 Å Cα RMSD).* ***b***, *Bottom copy translated 43 Å.* ***c***, *Upper copy translated 43 Å. Both additional copies occupy density not modeled in PDB 8ZPR.* ***d***, *Top-10 scores: ranks 1–4 occupy the deposited D2 register, where rank 1 is the identity overlay and ranks 2–4 are D2 reorientations of the same octamer, whereas ranks 5–8 and 9–10 are the bottom and upper translated copies.*

***Extended Data Table 1. Complete map-to-map and structure-to-map results on the 57-chain VESPER benchmark across all FlashVESPER configurations and baseline methods ($n = 171$ fits per row).*** *Every row evaluates the identical 171 benchmark cases spanning 57 chains across 9 EMDB maps of 3.9–18.0 Å resolution from identical starting poses. GPU FlashVESPER, VESPER_CUDA, CryoAlign, DiffFit, and PowerFit 6 ran on RTX 5090; all CPU methods, denoted CPU, ran under unified 48-core allocation on AMD EPYC 9654 nodes. Top-1 <2 Å and <6 Å counts include identical symmetric copy matches; CryoAlign ($n = 168$) and CryoAlign2 ($n = 167$) failed or timed out on 3–4 map-to-map cases, so overall median RMSD counts failures as $\infty$, and CryoAlign2 total wall time includes the 4 timed-out runs versus 1.30 h across 167 completed runs.*

| | Method / Variant | Top-1 ($n = 171$) | | Top-10 | RMSD | Med. | Total | Mem. |
|---|---|---|---|---|---|---|---|---|
| 3-4 | | <2 Å | <6 Å | <6 Å | (Å) | (s) | (h) | RSS/GPU |
| Map → Map | **FlashVESPER (10°, 2 Å)** | **166** | **168 (98%)** | **168 (98%)** | **0.22** | 0.90 | 0.04 | 510/696 |
| | FlashVESPER (10°, 3 Å) | 165 | 167 (98%) | 168 (98%) | 0.22 | 0.46 | 0.02 | 454/672 |
| | FlashVESPER (10°, 3 Å, fast mode) | 165 | 167 (98%) | 167 (98%) | 0.23 | 0.32 | 0.01 | 451/778 |
| | **FlashVESPER (def., 30°, 3 Å)** | **162** | **164 (96%)** | **166 (97%)** | **0.23** | **0.30** | **0.01** | 396/576 |
| | FlashVESPER (CPU, 10°, 3 Å) | 165 | 167 (98%) | 168 (98%) | 0.23 | 2.13 | 0.10 | 368/– |
| | FlashVESPER (CPU, 10°, 3 Å, fast mode) | 165 | 167 (98%) | 167 (98%) | 0.22 | 0.64 | 0.03 | 363/– |
| | FlashVESPER (CPU, 30°, 3 Å) | 162 | 164 (96%) | 166 (97%) | 0.23 | 0.48 | 0.02 | 366/– |
| | FlashVESPER (30°, 3 Å, Stage 2 only) | 157 | 164 (96%) | 165 (96%) | 0.50 | 0.41 | 0.02 | 420/870 |
| | FlashVESPER (30°, 3 Å, mode V) | 152 | 153 (89%) | 156 (91%) | 0.24 | 0.30 | 0.01 | 386/576 |
| | ChimeraX fitmap (CPU) | 116 | 126 (74%) | 126 (74%) | 0.56 | 113.18 | 13.23 | 228/– |
| | FlashVESPER (Stage 1 only, mode B) | 23 | 142 (83%) | 144 (84%) | 3.19 | 0.30 | 0.01 | 353/532 |
| | FlashVESPER (VESPER mode, 30°, 3 Å) | 11 | 124 (73%) | 129 (75%) | 3.58 | 0.29 | 0.01 | 13/510 |
| | VESPER_CUDA (mode V) | 11 | 124 (73%) | 129 (75%) | 3.58 | 15.27 | 0.79 | 1,465/5,366 |
| | VESPER (CPU ref.) | 0 | 123 (72%) | 130 (76%) | 4.73 | 6.53 | 0.28 | 4,533/– |
| | CryoAlign (168/171 ok) | 17 | 50 (29%) | 50 (29%) | 59.28 | 7.03 | 0.33 | 28,881/2,028 |
| | CryoAlign2 (CPU, 167/171 ok) | 34 | 48 (28%) | 48 (28%) | 65.66 | 31.70 | 1.82 | 3,374/– |
| | gmfit (CPU) | 4 | 17 (10%) | 20 (12%) | 69.65 | 51.36 | 2.67 | 2,066/– |
| Struct → Map | **FlashVESPER (def., 10°, 2.5 Å)** | **108** | **122 (71%)** | **133 (78%)** | **0.56** | **0.44** | **0.02** | 449/672 |
| | FlashVESPER (10°, 2.5 Å, fast mode) | 101 | 114 (67%) | 124 (73%) | 0.63 | 0.31 | 0.01 | 447/594 |
| | FlashVESPER (10°, 2.5 Å, Stage 2 only) | 108 | 121 (71%) | 130 (76%) | 1.01 | 0.55 | 0.03 | 428/608 |
| | FlashVESPER (CPU, 10°, 2.5 Å) | 108 | 122 (71%) | 133 (78%) | 0.60 | 1.96 | 0.09 | 351/– |
| | FlashVESPER (CPU, 10°, 2.5 Å, fast mode) | 101 | 114 (67%) | 124 (73%) | 0.65 | 0.61 | 0.03 | 344/– |
| | DEMO-EMfit (CPU) | 95 | 107 (63%) | 107 (63%) | 1.43 | 230.36 | 37.38 | 464/– |
| | FlashVESPER (10°, EMDB probe) | 87 | 99 (58%) | 102 (60%) | 1.27 | 0.50 | 0.02 | 472/742 |
| | FlashVESPER (10°, EMDB probe, fast mode) | 87 | 99 (58%) | 102 (60%) | 1.27 | 0.35 | 0.02 | 462/906 |
| | PowerFit 6 | 24 | 97 (57%) | 109 (64%) | 4.26 | 5.96 | 0.25 | 691/7,966 |
| | FlashVESPER (30°, EMDB probe) | 82 | 94 (55%) | 97 (57%) | 2.68 | 0.38 | 0.02 | 444/828 |
| | ChimeraX fitmap (CPU) | 67 | 88 (51%) | 91 (53%) | 4.28 | 52.70 | 4.02 | 227/– |
| | DiffFit | 57 | 78 (46%) | 80 (47%) | 34.18 | 4.73 | 0.25 | 2,004/1,104 |
| | FlashVESPER (Stage 1 only, mode B) | 18 | 77 (45%) | 83 (49%) | 36.80 | 0.33 | 0.02 | 438/924 |

| | Method / Variant | Top-1 ($n = 171$) | | Top-10 | RMSD | Med. | Total | Mem. |
|---|---|---|---|---|---|---|---|---|
| | FlashVESPER (30°, mode V, EMDB) | 41 | 51 (30%) | 63 (37%) | 56.74 | 0.34 | 0.02 | 456/1,016 |
| | Situs COLORES (CPU) | 44 | 50 (29%) | 50 (29%) | 64.05 | 18.14 | 1.57 | 565/– |
| | FlashVESPER (VESPER mode, 30°) | 3 | 42 (25%) | 48 (28%) | 57.19 | 0.33 | 0.02 | 428/972 |
| | VESPER_CUDA (mode V) | 3 | 42 (25%) | 48 (28%) | 57.19 | 18.26 | 0.87 | 1,492/5,190 |
| | gmfit (CPU) | 0 | 10 (6%) | 13 (8%) | 70.63 | 50.53 | 2.51 | 2,066/– |

***Extended Data Table 2. Effect of atomic-structure simulation resolution on structure-to-map accuracy across the 57-chain VESPER benchmark ($n = 171$ cases, FlashVESPER at 10°, 3 Å, mode B, exhaustive).*** *Using the map’s EMDB-reported resolution (3.9–18.0 Å) blurs the idealized atomic probe and erases local secondary-structure gradients used by Difference-of-Gaussians vectors; fixing the simulated probe at 2.5 Å maximizes both Top-1 precision and search speed.*

| Simulated Probe | $n$ | Top-1 ($n = 171$) | | Top-10 | Med. RMSD | Med. wall |
|---|---|---|---|---|---|---|
| 3-4 Resolution | | <2 Å | <6 Å | <6 Å | (Å) | (s) |
| EMDB reported (3.9–18.0 Å) | 171 | 87 | 99 (58%) | 102 (60%) | 1.27 | 0.50 |
| 4.0 Å | 171 | 99 | 111 (65%) | – | 0.48 | 0.6 |
| 3.5 Å | 171 | 100 | 112 (65%) | – | 0.46 | 0.6 |
| 3.0 Å | 171 | 103 | 115 (67%) | – | 0.58 | 0.6 |
| **2.5 Å (default)** | **171** | **108** | **122 (71%)** | **133 (78%)** | **0.56** | **0.44** |
| 2.0 Å | 171 | 104 | 118 (69%) | – | 0.99 | 0.6 |
| 1.5 Å | 171 | 107 | 121 (71%) | 130 (76%) | 0.99 | 0.62 |
| 1.0 Å | 171 | 99 | 118 (69%) | 132 (77%) | 1.64 | 0.61 |

***Extended Data Table 3. Three-stage execution time breakdown of FlashVESPER across representative maps from the 57-chain VESPER benchmark (3 Å search grid, mode B, CUDA RTX 5090).*** *Stage 1 includes rotation setup, 4- or 5-pass fused 3D FFT rotational search over all $N_R$ super-Fibonacci orientations ($N_R = 23,328$ at 10°; 864 at 30°; ~3,134–3,237 in 10° fast mode), and quaternion/translation deduplication; Stage 2 runs up to 100 steps of unit-renormalized trilinear ascent on 128 candidates; Stage 3 runs up to 40 steps of deposited-map L-BFGS on the top 10 unique poses. Query rows: Struct (2.5 Å), structure-to-map with the default atomic probe; Struct (EMDB), structure-to-map with the probe set to each map’s EMDB-reported resolution listed in column 1; Map, map-to-map. Under both exhaustive and fast modes, Stage 1 remains the rate-limiting step.*

| Map (res.) | Query (probe / mode) | $A$ | $N^3$ | Stage 1 | Stage 2 | Stage 3 | Total |
| --- | --- | --- | --- | --- | --- | --- | --- |
| | | | | ms (%) | ms (%) | ms (%) | ms |
| EMD-3238 (4.1 Å) | Struct (2.5 Å) | 10° | $56^3$ | **133 (92%)** | 1 (1%) | 11 (8%) | 145 |
| | Map | 10° | $60^3$ | **146 (97%)** | 2 (1%) | 3 (2%) | 151 |
| | Struct (2.5 Å, fast mode) | 10° | $56^3$ | **19 (68%)** | 1 (4%) | 8 (29%) | 28 |
| | Map (fast mode) | 10° | $60^3$ | **22 (88%)** | 1 (4%) | 2 (8%) | 25 |
| | Struct (2.5 Å) | 30° | $56^3$ | **13 (57%)** | 1 (4%) | 9 (39%) | 23 |
| | Map | 30° | $60^3$ | **15 (75%)** | 2 (10%) | 3 (15%) | 20 |
| | Struct (EMDB) | 10° | $60^3$ | **151 (88%)** | 3 (2%) | 17 (10%) | 171 |
| | Struct (EMDB) | 30° | $60^3$ | 15 (44%) | 3 (9%) | 16 (47%) | 34 |
| EMD-3591 (7.7 Å) | Struct (2.5 Å) | 10° | $84^3$ | **294 (94%)** | 3 (1%) | 16 (5%) | 313 |
| | Map | 10° | $84^3$ | **300 (94%)** | 5 (2%) | 13 (4%) | 318 |
| | Struct (2.5 Å, fast mode) | 10° | $84^3$ | **53 (76%)** | 2 (3%) | 15 (21%) | 70 |
| | Map (fast mode) | 10° | $84^3$ | **55 (80%)** | 4 (6%) | 10 (14%) | 69 |
| | Struct (2.5 Å) | 30° | $84^3$ | **31 (55%)** | 3 (5%) | 22 (39%) | 56 |
| | Map | 30° | $84^3$ | **34 (63%)** | 5 (9%) | 15 (28%) | 54 |
| | Struct (EMDB) | 10° | $84^3$ | **302 (77%)** | 10 (3%) | 82 (21%) | 394 |
| | Struct (EMDB) | 30° | $84^3$ | 32 (27%) | 9 (8%) | 77 (65%) | 118 |
| EMD-8706 (10.5 Å) | Struct (2.5 Å) | 10° | $72^3$ | **225 (93%)** | 3 (1%) | 13 (5%) | 241 |
| | Map | 10° | $72^3$ | **231 (96%)** | 6 (2%) | 3 (1%) | 240 |
| | Struct (2.5 Å, fast mode) | 10° | $72^3$ | **38 (78%)** | 2 (4%) | 9 (18%) | 49 |
| | Map (fast mode) | 10° | $72^3$ | **38 (84%)** | 4 (9%) | 3 (7%) | 45 |
| | Struct (2.5 Å) | 30° | $72^3$ | **17 (53%)** | 3 (9%) | 12 (38%) | 32 |
| | Map | 30° | $72^3$ | **18 (67%)** | 6 (22%) | 3 (11%) | 27 |

| **Map (res.)** | **Query (probe / mode)** | $A$ | $N^3$ | **Stage 1** | **Stage 2** | **Stage 3** | **Total** |
|---|---|---|---|---|---|---|---|
| EMD-9515 (3.9 Å) | Struct (EMDB) | 10° | $72^3$ | **249 (77%)** | 16 (5%) | 60 (18%) | 325 |
| | Struct (EMDB) | 30° | $72^3$ | 19 (22%) | 12 (14%) | 56 (64%) | 87 |
| | Struct (2.5 Å) | 10° | $84^3$ | **261 (92%)** | 3 (1%) | 20 (7%) | 284 |
| | Map | 10° | $84^3$ | **266 (97%)** | 3 (1%) | 6 (2%) | 275 |
| | Struct (2.5 Å, fast mode) | 10° | $84^3$ | **51 (77%)** | 2 (3%) | 13 (20%) | 66 |
| | Map (fast mode) | 10° | $84^3$ | **52 (87%)** | 3 (5%) | 5 (8%) | 60 |
| | Struct (2.5 Å) | 30° | $84^3$ | **32 (56%)** | 3 (5%) | 22 (39%) | 57 |
| | Map | 30° | $84^3$ | **32 (80%)** | 3 (8%) | 5 (12%) | 40 |
| | Struct (EMDB) | 10° | $84^3$ | **269 (86%)** | 6 (2%) | 36 (12%) | 311 |
| | Struct (EMDB) | 30° | $84^3$ | 32 (44%) | 6 (8%) | 35 (48%) | 73 |

***Extended Data Table 4. Parameters, retrieval rankings, Z-scores, and runtimes for database search and experimental fitting case studies.***

| Case Study | Inputs & Contours | Search / Fitting Parameters | Runtime & Outcome |
| --- | --- | --- | --- |
| RS3 Proteome Identification | EMD-46494 (0.0037, 4 crops defined by PDB 9D2F chains V/X/Y/D +8 Å box); 21,615 Mouse AFDB v4 models | 3 Å grid, 30° step, 4 Å sim. probe, mode B (3/8 Å), ascent on, L-BFGS off; 2$\times$ A6000 GPUs (exhaustive and fast modes) | Fast mode: 11 min 35 s (695.3 s; ~124.3 pairs/s): MDH1 #1 (30.61), AKAP14 #1 (11.94), STYXL1 #1 (21.13), C10ORF53 #43 (10.29). Exhaustive: 30.0 min (1,801.6 s): MDH1 #1 (30.60), AKAP14 #1 (11.93), STYXL1 #1 (21.12), C10ORF53 #55 (10.24). |
| DomainFit (density2) | EMD-29685 density2 (0.886); 365 CCTBX domains across 155 available AFDB v6 models | 3 Å grid, 10° step, default 2.5 Å sim. probe, mode B, ascent + L-BFGS; RTX 5090 CUDA and 16-core Ryzen 9 CPU | GPU fast mode: 7.75 s (0.12 s DB; 12,654 MiB): I7M317_D1 #1 (23.13), I7MLV6_D3 #2 (22.76), #3 Q24GM1_D1 (9.19). GPU exh.: 42.10 s (#1 23.17, #2 22.25). CPU fast mode: 247.20 s (4.1 min; identical Z). |
| DomainSeeker (A & B) | Neighboring densities A, B (0.002); 21 PAE/clique domains from 10 proteins | 3 Å grid, 10° step, default 2.5 Å sim. probe, mode B, ascent + L-BFGS, density only; RTX 5090 CUDA and 16-core Ryzen 9 CPU | GPU fast mode: 1.41 s (0.13 s DB; 1,450 MiB): A Q6X6Z7_D0 #1 (20.39 vs. 18.41), B Q9D485_D1 #1 (17.52 vs. 12.56). GPU exh.: 5.44 s (A 20.23, B 16.43). CPU fast mode: 29.79 s (identical Z within $< 5 \times 10^{-4}$). |
| VESPER Partial-Map Retrieval | 643 searchable EMDB maps (2 obsolete omitted; EMDB primary contour or $\mu + 3\sigma$ for 4 maps); 4 queries (excl. self) | 7 Å grid, 30° step, adaptive mode B (5.25/14.0 Å; plus fixed 3/8 Å and mode V ablations), top-10 ascent, L-BFGS off | Adaptive B (1$\times$ A6000, 221.0 s DB): 132.2 s in fast mode (4/4 Top-1; 25/41 recall; EMD-8726 #1 [12.80], EMD-3537 #1 [37.42]); 164.1 s exh. (4/4; 25/41; #1 [13.41], #2 [37.47]). Fixed 3/8 Å (2$\times$ A6000): 98.9 s exh. (15/41; #171/#104) / 80.2 s in fast mode (17/41). Mode V (2$\times$ A6000, 249.3 s DB): 103.5 s ascent / 75.9 s VESPER mode (22/41; #11/#1, #2). |
| Two-Reference Pairwise Fits | Queries EMD-8409, EMD-8675 vs references EMD-8726, EMD-3537 | 3 Å grid, 10° step, mode B, ascent + L-BFGS; A6000 GPU (exhaustive and fast modes) | V-ATPase: 1.29 s in fast mode ($Z = 31.41$) / 5.09 s exh. (31.04), EMD-8409$\rightarrow$8726 #1. Proteasome: 1.49 s in fast mode (69.03) / 3.13 s exh. (64.05), EMD-8675$\rightarrow$3537 #1. |
| Condensin Arm$\rightarrow$Full | EMD-10947 (0.45) $\rightarrow$ EMD-10951 (0.05); 3 perturbed starts | 3 Å grid, 30°/10° step, mode B (3/8 Å), RTX A6000 | 1.93–2.01 s (30° exh.) / 2.13–2.20 s (10° fast mode) / 6.39–6.46 s (10° exh.); RMSD 0.006–0.068 Å (30°) and 0.001–0.089 Å (10°). |
| Mouse NPC Inner Ring | EMD-52154 (mouse ES, 0.30) $\rightarrow$ EMD-52160 (mouse NP, 0.25); 3 starts | 10.728 Å grid, 30°/10° step, mode B (12/30 Å), RTX A6000 | 0.28–0.32 s (30° exh.) / 0.45–0.46 s (10° fast mode) / 2.68–2.69 s (10° exh.); Pearson $r$: 0.294→ 0.685; ~23 Å CR inward shift. |
| EcGK filament registers | EMD-60352 (0.05) $\leftarrow$ complete PDB 8ZPR octamer | 3 Å grid, 10° step, 2.5 Å probe, mode B, ascent + L-BFGS; Apple M2 Pro (Metal) | 0.70 s in fast mode / 5.0 s exh.; pose 1 0.00 Å vs deposited 8ZPR; additional copies at ±43 Å (ranks 5–8 bottom, 9–10 upper). |

### Supplementary Note 1: GPU Memory Hierarchy, IO-Aware Kernel Fusion, and Three-Stage Computational Complexity

**Why exhaustive 3D FFT rotational correlation is memory-bandwidth bound.** Modern GPUs exhibit a steep bandwidth and capacity hierarchy across three memory tiers (Extended Data Fig. 1a): on-chip static random-access memory (**SRAM**), comprising register files and L1/shared memory at ~384 KB per streaming multiprocessor or ~16 MB total on an NVIDIA RTX 5090, operating at ~20–30 TB/s; off-chip global high-bandwidth/GDDR7 memory (**HBM/GDDR7**, 32 GB) operating at ~1.8 TB/s; and host CPU DRAM accessed over PCIe at ~ 32–64 GB/s. In exhaustive rotational correlation over $N_R$ orientations on an $N^3$ cubic grid, each orientation requires rotating a 3-component vector volume $\hat{\boldsymbol{v}}_{\text{qry}} \in \mathbb{R}^{3 \times N^3}$, performing three forward 3D FFTs, accumulating the 3-vector spectral inner product $\sum_{d=1}^{3} \hat{V}_{\text{ref},d} \odot \overline{\hat{U}_{\text{qry},d}}$, executing an inverse 3D FFT, and finding the maximum translational shift $\boldsymbol{t}^* \in \mathbb{Z}_N^3$. Each 1D butterfly stage and pointwise complex multiply performs only $\mathcal{O}(\log N)$ or $\mathcal{O}(1)$ floating-point operations per complex word, keeping arithmetic intensity far below the GPU ridge point.

In an un-fused GPU 3D FFT pipeline (Extended Data Fig. 1a), separate GPU kernels execute full-grid rotation, standalone library 3D cuFFT routines along $z, y, x$, spectral 3-vector dot-product accumulation, 3-axis inverse cuFFT, and peak argmax reduction, repeatedly streaming full $N^3$ complex 3-vector tensors back and forth to off-chip global HBM between passes (0.85 s search time at 5° in our C++/CUDA batched cuFFT implementation on EMD-17127/8ORJ). In the earlier PyTorch-based VESPER_CUDA implementation[1] developed for DiffModeler[2], dispatching each rotation individually through general Python and PyTorch[3] tensor operators and torch.fft launched separate matrix-multiply, rounding, mask, gather, and scatter operators over all $N^3$ voxels along with 4 device-to-host synchronization transfers per rotation, totaling 37 operator launches and 4 host waits per rotation at ~30% GPU active time and requiring 277 μs per rotation (52 s search and 66 s wall time across $N_R = 184{,}176$ rotations at 5°).

**IO-aware four-pass kernel fusion.** Following the IO-aware design principle[4] of keeping intermediate states inside fast on-chip SRAM to avoid slow HBM round-trips, FlashVESPER reorganizes batched rotational FFT correlation into **four device-resident fused passes** over auto-tuned batches of 16–32 orientations across dual alternating GPU streams whenever shared memory accommodates a full $yz$-plane, falling back to five passes on larger grids and tiled volumes (Extended Data Fig. 1a):

1. *Pass 1, active-sphere rotation and forward $z/y$-FFT in SRAM*: Threads cover only the tight bounding box of the query’s circumscribed sphere rather than all $N^3$ grid voxels, interpolating rotated query vectors directly into registers and shared memory to complete forward 1D FFTs along both $z$ and $y$ before writing once, or splitting into separate $z$- and $y$-FFT passes when shared memory limits require.

2. *Pass 2, fused forward $x$-FFT, 3-vector conjugate dot product, and inverse $x$-FFT in SRAM*: Each $x$-pencil is transformed into frequency space inside registers and SRAM, multiplied and summed across all three vector components against the cached single- or half-precision reference spectrum $\widehat{\boldsymbol{V}}_{\text{ref}}$, and immediately inverse-transformed along $x$ **without ever materializing the 3-component 3D query spectrum in global HBM**.

3. *Pass 3, inverse $y/z$-FFT and per-line maximum in SRAM*: On-chip 1D inverse transforms along $y$ and $z$ are paired with shared-memory per-line maximum reduction, splitting into separate inverse $y$ and $z$ passes when shared memory limits require.

4. *Pass 4, block-wide shared-memory argmax*: Parallel reduction over line maxima emits per-rotation global peaks $(S_{\text{max},i}, \boldsymbol{t}_i^*)$, copying compact records to host memory only once every 4,096 rotations (∼0.2–0.4 kernel launches per rotation).

This fused architecture outperforms the C++/CUDA un-fused batched cuFFT pipeline (0.85 s) by 2.3× at 0.37 s search time at 5° (2.03 μs/rot; 0.65 s total wall time) and reduces per-rotation search latency 137-fold (277 μs → 2.03 μs; 139× faster search from 52 s to 0.37 s and 101× faster end-to-end) compared with PyTorch-based VESPER_CUDA. Under mode B at 5° (186,624 rotations), optional half-precision spectral correlation lowers search time from 0.74 s to 0.55 s, and fast mode completes in 0.038 s across 6,626 rotations.

**Three-stage runtime breakdown and why Stage 1 is the rate-limiting step.** In the continuous three-stage FlashVESPER pipeline, the asymptotic complexities of the three stages govern their wall-clock shares (Extended Data Fig. 1b–d, Extended Data Table 3):

$$
\begin{aligned}
& \mathcal{O}(N_R\, N^3 \log N) && \text{Stage 1: global FFT search over } SO(3) \times \mathbb{Z}_N^3 \\
\gg\ & \mathcal{O}\big(K_2\, T_{\text{ref}}\, |\Omega_{\text{qry}}|\, |\mathcal{B}_{3\sigma_{\text{sim}}}|\big) && \text{Stage 3: deposited-map L-BFGS } (K_2 = 10) \\
>\ & \mathcal{O}\big(K_1\, T_{\text{asc}}\, |\Omega_{\text{qry}}|\big) && \text{Stage 2: off-grid ascent } (K_1 = 128).
\end{aligned}
$$

- **Stage 1 global search**: Stage 1 must exhaustively sweep all $N_R = \text{round}(360^2 \cdot 180/A^3)$ rotations across the entire $N^3$ periodic grid, so its cost scales linearly with $N_R$ (864 rotations at 30°; 23,328 at 10°; 186,624 at 5°). At 10°, which is the default for structure-to-map and high-precision map-to-map fitting, Stage 1 takes 133–300 ms on representative complexes from the 57-chain VESPER benchmark, accounting for **92–97%** of total three-stage execution time. Even at 30° with 27× fewer rotations, Stage 1 remains the largest component at 13–34 ms (**53–80%** of three-stage time across default map and structure runs). In coarse-to-fine fast mode at 10°, focusing Voronoi neighborhoods after a coarse scan trims Stage 1 to 19–55 ms (68–88% of three-stage time).

- **Stage 2 off-grid vector ascent**: Stage 2 takes 1–6 ms (1–2% at 10°) and is completely independent of $N_R$; it optimizes only the top $K_1 = 128$ deduplicated candidate poses for $T_{\text{asc}} = 100$ steps, evaluating only the sparse active query points $|\Omega_{\text{qry}}| \ll N^3$ via $\mathcal{O}(1)$ 8-corner trilinear lookups on the coarse 3 Å reference vector grid inside a single GPU kernel.

- **Stage 3 deposited-map refinement**: Stage 3 takes 3–22 ms (1–8% at 10°) by refining only the top $K_2 = 10$ deduplicated basins for up to $T_{\text{ref}} = 40$ L-BFGS steps on the original deposited map $I_{\text{ref}}$. For map-to-map fitting, each active query voxel performs a single trilinear read (3–15 ms). For structure-to-map fitting, the default $R_{\text{sim}} = 2.5$ Å probe ($\sigma_{\text{sim}} \approx 0.72$ Å) restricts each heavy atom’s Gaussian deposition read to a compact spherical neighborhood of radius $3\sigma_{\text{sim}} \approx 2.16$ Å (9–22 ms). By contrast, overriding $R_{\text{sim}}$ with a map’s EMDB-reported resolution (7.7 Å on EMD-3591 or 10.5 Å on EMD-8706) expands $3\sigma_{\text{sim}}$ to 6.67–9.09 Å, increasing the local neighborhood volume $(R_{\text{sim}}/2.5)^3$ by **29–74-fold** and slowing Stage 3 up to 5.1-fold (17–82 ms at 10°) while simultaneously blurring structural gradients (Extended Data Fig. 1d, Extended Data Table 3).

### Supplementary Note 2: Algorithmic Pseudocode

Supplementary Algorithms 1–4 specify the complete execution flow of Stage 1 global kernel-fused search[5], Stage 2 unit-renormalized off-grid vector ascent, Stage 3 deposited-map L-BFGS refinement[6], and cohort-batched / spatially tiled database retrieval.

**Supplementary Algorithm 1: Stage 1: Band-pass vector field construction and super-Fibonacci kernel-fused FFT global search**

**Require:** $I_{\text{ref}}, I_{\text{qry}}$, contour thresholds $(t_{\text{ref}}, t_{\text{qry}})$, grid spacing $w$, angular step $A$, probe resolution $R_{\text{sim}}$

**Ensure:** Top 128 deduplicated poses $\mathcal{P}_1 = \{(\boldsymbol{R}_m, \boldsymbol{s}_m)\}_{m=1}^{128}$ and rotation maxima $\{S_{\text{max},i}\}_{i=0}^{N_R-1}$

**if** $I_{\text{qry}}$ is an atomic model $\{(\boldsymbol{a}_a, m_a)\}$ **then**

$$\sigma_{\text{sim}} \leftarrow R_{\text{sim}}/(2\sqrt{3})$$

$I_{\text{qry}}(\boldsymbol{x}') \leftarrow \sum_a m_a \exp(-\| \boldsymbol{x}' - \boldsymbol{a}_a \|_2^2/(2\sigma_{\text{sim}}^2))$ *// atomic Gaussian deposition*

**end if**

**for** $v \in \{\text{ref}, \text{qry}\}$ **do**

$$M_v(\boldsymbol{x}') \leftarrow I_v(\boldsymbol{x}') \cdot \mathbf{1}[I_v(\boldsymbol{x}') > t_v]$$

Compute $\boldsymbol{g}_{B,v}(\boldsymbol{x})$ via Eq. (1) on cubic $N^3$ grid $(w, \boldsymbol{o}_v)$

$\hat{\boldsymbol{v}}_{B,v}(\boldsymbol{x}) \leftarrow \boldsymbol{g}_{B,v}(\boldsymbol{x})/\| \boldsymbol{g}_{B,v}(\boldsymbol{x}) \|_2$ *// DoG unit vector field*

**end for**

$\boldsymbol{c} \leftarrow |\Omega_{\text{qry}}|^{-1} \sum_{\boldsymbol{x} \in \Omega_{\text{qry}}} \boldsymbol{x}$; $\hat{\boldsymbol{V}}_{\text{ref}}(\boldsymbol{\omega}) \leftarrow \mathcal{F}_{3\text{D}}[\hat{\boldsymbol{v}}_{B,\text{ref}}]$

$N_R \leftarrow \text{round}(360^2 \cdot 180/A^3)$

**for** $i = 0, \ldots, N_R - 1$ **do**

$s_i \leftarrow i + 1/2, \quad t_i \leftarrow s_i/N_R$; $q_i \in S^3$ via Eq. (3), $\boldsymbol{R}_i \leftarrow \text{QuatToMat}(q_i)$

**end for**

**for** each auto-tuned rotation batch $\mathcal{B} \subset \{0, \ldots, N_R - 1\}$ **do** *// 4 fused passes (5 on large grids)*

Pass 1 (SRAM): $\boldsymbol{U}_i(\boldsymbol{x}) \leftarrow \boldsymbol{R}_i \, \hat{\boldsymbol{v}}_{B,\text{qry}}(\boldsymbol{c} + \boldsymbol{R}_i^\top(\boldsymbol{x} - \boldsymbol{c})), \; \tilde{\boldsymbol{U}}_i^{(yz)} \leftarrow \mathcal{F}_{yz}[\boldsymbol{U}_i]$ *//* $z/y$*-FFT*

Pass 2 (SRAM): $C_i^{(yz)} \leftarrow \mathcal{F}_x^{-1}\left[\sum_{d=1}^{3} \hat{V}_{\text{ref},d} \odot \overline{\mathcal{F}_x[\tilde{\boldsymbol{U}}_{i,d}^{(yz)}]}\right]$ *// dot /* $x$*-iFFT*

Pass 3 (SRAM): $\boldsymbol{L}_i \leftarrow \text{line\_max}_z\left(\mathcal{F}_{yz}^{-1}[C_i^{(yz)}]\right)$ *//* $y/z$*-iFFT + max*

Pass 4 (SRAM): $\boldsymbol{t}_i^* \leftarrow \text{argmax}_{\boldsymbol{t} \in \mathbb{Z}_N^3} S_{\text{FFT}}(\boldsymbol{R}_i, \boldsymbol{t}), \quad S_{\text{max},i} \leftarrow S_{\text{FFT}}(\boldsymbol{R}_i, \boldsymbol{t}_i^*)$ *// block-wide argmax*

**end for**

$\mathcal{P}_1 \leftarrow \text{TopK}_{128}(\{(\boldsymbol{R}_i, \boldsymbol{s}_i)\} \mid 2\arccos|q_i \cdot q_j| \geq 30^\circ \; \vee \; \| \boldsymbol{t}_i^* - \boldsymbol{t}_j^* \|_\infty > 1 \;\; \forall j \in \mathcal{P}_1)$

**Supplementary Algorithm 2: Stage 2: Unit-renormalized trilinear off-grid gradient ascent**

**Require:** $\mathcal{P}_1 = \{(\boldsymbol{R}_m, \boldsymbol{s}_m)\}_{m=1}^{128}$, active query vectors $\{(\boldsymbol{r}_k, \boldsymbol{u}_k)\}$, reference field $\widehat{\boldsymbol{v}}_{B,\mathrm{ref}}$ on $(w, \boldsymbol{o})$

**Ensure:** Deduplicated continuous poses $\mathcal{P}_2 = \{(\boldsymbol{R}'_j, \boldsymbol{s}'_j)\}$ ranked by $S_{\mathrm{asc}}$

**for** $m = 1, \ldots, 128$ **in parallel do**

**for** $s = 0, \ldots, 99$ **do**

$$\forall k:\ \boldsymbol{p}_k \leftarrow \boldsymbol{R}_m \boldsymbol{r}_k + \boldsymbol{s}_m, \quad \boldsymbol{l}_k \leftarrow \lfloor (\boldsymbol{p}_k - \boldsymbol{o})/w \rfloor, \quad \boldsymbol{g}_k \leftarrow (\boldsymbol{p}_k - \boldsymbol{o})/w - \boldsymbol{l}_k$$

$$\boldsymbol{f}_k \leftarrow \sum_{c=0}^{7} w_c(\boldsymbol{g}_k)\, \widehat{\boldsymbol{v}}_{B,\mathrm{ref}}(\boldsymbol{l}_k + \boldsymbol{d}_c), \quad h_k \leftarrow \sum_{c:\widehat{\boldsymbol{v}}_c \neq \boldsymbol{0}} w_c(\boldsymbol{g}_k)$$

$$\boldsymbol{n}_k \leftarrow \boldsymbol{f}_k / \| \boldsymbol{f}_k \|_2, \quad \boldsymbol{a}_k \leftarrow \boldsymbol{R}_m \boldsymbol{u}_k, \quad \boldsymbol{a}_{k,\perp} \leftarrow (\boldsymbol{I} - \boldsymbol{n}_k \boldsymbol{n}_k^{\top}) \boldsymbol{a}_k$$

$$\boldsymbol{d}_k \leftarrow \frac{1}{w} \left[ (\boldsymbol{a}_k \cdot \boldsymbol{n}_k) \nabla_{\boldsymbol{g}_k} h_k + \frac{h_k}{\| \boldsymbol{f}_k \|_2} \sum_{c=0}^{7} (\nabla_{\boldsymbol{g}_k} w_c) \left( \boldsymbol{a}_{k,\perp} \cdot \widehat{\boldsymbol{v}}_{B,\mathrm{ref}}(\boldsymbol{l}_k + \boldsymbol{d}_c) \right) \right]$$

$$\nabla_{\boldsymbol{s}} S_{\mathrm{asc}} \leftarrow \sum_k \boldsymbol{d}_k, \qquad \boldsymbol{\tau} \leftarrow \sum_k (\boldsymbol{a}_k \times h_k \boldsymbol{n}_k + \boldsymbol{R}_m \boldsymbol{r}_k \times \boldsymbol{d}_k)$$

$\alpha_s \leftarrow 1/2\,(1 + \cos(\pi s/100))$ *// cosine step-size decay*

$\boldsymbol{s}_m \leftarrow \boldsymbol{s}_m + \alpha_s\, \Delta \boldsymbol{s}_s(\nabla_{\boldsymbol{s}} S_{\mathrm{asc}}), \quad \boldsymbol{R}_m \leftarrow \exp([\alpha_s\, \Delta \boldsymbol{\theta}_s(\boldsymbol{\tau})]_{\times})\, \boldsymbol{R}_m$ *//* $SE(3)$ *step*

**end for**

**end for**

$\mathcal{P}_2 \leftarrow \mathrm{TopK}_{\mathrm{pool}}(\{(\boldsymbol{R}_m, \boldsymbol{s}_m)\} \mid \mathrm{ang}(\boldsymbol{R}_m, \boldsymbol{R}'_j) \geq 5^{\circ} \ \vee \ \| \boldsymbol{s}_m - \boldsymbol{s}'_j \|_2 \geq w \ \ \forall j \in \mathcal{P}_2)$

**Supplementary Algorithm 3: Stage 3: Deposited-map L-BFGS refinement**

**Require:** $\mathcal{P}_2 = \{(\boldsymbol{R}'_j, \boldsymbol{s}'_j)\}$, original deposited volume $I_{\mathrm{ref}}$, weighted samples $\{(\boldsymbol{r}_k, w_k)\}$

**Ensure:** Refined continuous poses $\mathcal{P}_3 = \{(\boldsymbol{R}^*_j, \boldsymbol{s}^*_j)\}$

**for** each $(\boldsymbol{R}'_j, \boldsymbol{s}'_j) \in \mathcal{P}_2$ **do**

$$\boldsymbol{\xi}_0 \leftarrow (\boldsymbol{s}'_j, \boldsymbol{0}) \in \mathbb{R}^6, \quad \boldsymbol{R}(\boldsymbol{\theta}) = \boldsymbol{R}_z(\theta_z) \boldsymbol{R}_y(\theta_y) \boldsymbol{R}_x(\theta_x) \boldsymbol{R}'_j$$

$$\forall k:\ \boldsymbol{p}_k(\boldsymbol{\xi}) = \boldsymbol{R}(\boldsymbol{\theta}) \boldsymbol{r}_k + \boldsymbol{s}$$

**for** $t = 0, \ldots, 39$ **do**

**if** atomic query **then**

$$S_{\mathrm{ref}}(\boldsymbol{\xi}_t) \leftarrow \sum_k w_k \sum_{\boldsymbol{j} \in \mathcal{B}_{3\sigma_{\mathrm{sim}}}(\boldsymbol{p}_k)} I_{\mathrm{ref}}(\boldsymbol{j}) \exp\left( -\| \boldsymbol{p}_k - \boldsymbol{x}_{\boldsymbol{j}} \|_2^2 / (2\sigma_{\mathrm{sim}}^2) \right)$$

$$\boldsymbol{d}_k \leftarrow -\frac{w_k}{\sigma_{\mathrm{sim}}^2} \sum_{\boldsymbol{j} \in \mathcal{B}_{3\sigma_{\mathrm{sim}}}(\boldsymbol{p}_k)} I_{\mathrm{ref}}(\boldsymbol{j}) \exp\left( -\| \boldsymbol{p}_k - \boldsymbol{x}_{\boldsymbol{j}} \|_2^2 / (2\sigma_{\mathrm{sim}}^2) \right) (\boldsymbol{p}_k - \boldsymbol{x}_{\boldsymbol{j}})$$

**Supplementary Algorithm 1: Stage 1: Band-pass vector field construction and super-Fibonacci kernel-fused FFT global search**

**else** *// map-to-map query*

$$S_{\text{ref}}(\boldsymbol{\xi}_t) \leftarrow \sum_k w_k \, \tilde{I}_{\text{ref}}(\boldsymbol{p}_k), \qquad \boldsymbol{d}_k \leftarrow w_k \, \nabla_{\boldsymbol{p}_k} \tilde{I}_{\text{ref}}(\boldsymbol{p}_k)$$

**end if**

$$\nabla_{\boldsymbol{s}} S_{\text{ref}} \leftarrow \sum_k \boldsymbol{d}_k \,, \qquad \frac{\partial S_{\text{ref}}}{\partial \theta_\alpha} \leftarrow \sum_k \boldsymbol{d}_k^{\top} \left( \frac{\partial \boldsymbol{R}(\boldsymbol{\theta})}{\partial \theta_\alpha} \, \boldsymbol{r}_k \right) \quad (\alpha \in \{x, y, z\})$$

$\boldsymbol{g}_t \leftarrow -\nabla_{\boldsymbol{\xi}} S_{\text{ref}}(\boldsymbol{\xi}_t), \qquad \boldsymbol{p}_t \leftarrow -\boldsymbol{H}_t \, \boldsymbol{g}_t$ *// two-loop L-BFGS inverse-Hessian*

$\boldsymbol{\xi}_{t+1} \leftarrow \boldsymbol{\xi}_t + \lambda_t \, \boldsymbol{p}_t$ *// backtracking line search; update* $(\boldsymbol{\delta}_t, \boldsymbol{y}_t)$

**end for**

**end for**

$\mathcal{P}_3 \leftarrow \text{TopK}_{10}\left(\{(\boldsymbol{R}_j^*, \boldsymbol{s}_j^*)\} \;\middle|\; \text{ang}(\boldsymbol{R}_j^*, \boldsymbol{R}_l^*) \geq 5^\circ \; \vee \; \| \boldsymbol{s}_j^* - \boldsymbol{s}_l^* \|_2 \geq w \quad \forall l \in \mathcal{P}_3\right)$

**Supplementary Algorithm 4: Cohort-batched and spatially tiled database retrieval**

**Require:** Indexed reference library $\mathcal{D} = \bigsqcup_N \mathcal{D}_N$, query set $\mathcal{Q}$, cohort size limit $B_{\max} = 64$

**Ensure:** Ranked hits $\{(r, Z_{q,r}, \mathcal{P}_3^{(q,r)})\}$ per query $q \in \mathcal{Q}$

Precompute fp16 spectra $\widehat{\boldsymbol{V}}_{\text{ref},r}^{(\text{fp16})} \leftarrow \text{fp16}\left(\mathcal{F}_{3\text{D}}[\widehat{\boldsymbol{v}}_{B,\text{ref},r}]\right)$ for $r \in \mathcal{D}_N$ *// or padded FFT groups in fast mode*

Partition $\mathcal{Q} = \bigsqcup_c \mathcal{C}_c$ with $|\mathcal{C}_c| \leq B_{\max}$ *// overlap CPU*$(\mathcal{C}_{c+1})$ */ GPU*$(\mathcal{C}_c)$

**for** each cohort $\mathcal{C}_c$ and cubic grid group $\mathcal{D}_N$ **do**

Compute shared rotated query spectra $\widehat{\boldsymbol{U}}_{q,i} \leftarrow \mathcal{F}_{3\text{D}}\left[\boldsymbol{R}_i \widehat{\boldsymbol{v}}_{B,\text{qry},q}(\boldsymbol{c}_q + \boldsymbol{R}_i^{\top}(\cdot - \boldsymbol{c}_q))\right]$

**for** each pair $(q, r) \in \mathcal{C}_c \times \mathcal{D}_N$ **do** *// or tiled* $\Omega_\tau \subset \mathbb{Z}_N^3$ *if* $N \geq N_{\text{tile}}$

$$S_{\max,i}^{(q,r)} \leftarrow \text{max}_{\boldsymbol{t}} \mathcal{F}_{3\text{D}}^{-1} \left[ \sum_{d=1}^{3} \widehat{V}_{\text{ref},r,d}^{(\text{fp16})} \odot \overline{\widehat{U}_{q,i,d}} \right] (\boldsymbol{t}), \qquad S_{\max}^{(q,r)} \leftarrow \text{max}_i S_{\max,i}^{(q,r)}$$

Sort $S_{(1)} \leq \cdots \leq S_{(N_R)}$; link $S_{(a+1)} - S_{(a)} \leq 0.20 \, (S_{(N_R)} - S_{(1)}) \Rightarrow \{\mathcal{K}_\ell\}$

$$\mathcal{K}^* \leftarrow \text{argmax}_{\mathcal{K}_\ell} |\mathcal{K}_\ell|, \qquad \mu_{\text{bg}} \leftarrow |\mathcal{K}^*|^{-1} \sum_{s \in \mathcal{K}^*} s$$

$$\sigma_{\text{bg}} \leftarrow \text{std}(\mathcal{K}^*), \qquad Z_{q,r} \leftarrow (S_{\max}^{(q,r)} - \mu_{\text{bg}}) / \sigma_{\text{bg}}$$

**end for**

**end for**

Rescore top-$K$ hits $(q, r)$ in fp32 (skipped in fast mode) and execute Stage 2/Stage 3
